# Genomic Epidemiology of *Klebsiella pneumoniae* Species Complex from Neonatal Bloodstream Infection in Ghana and Nigeria

**DOI:** 10.64898/2026.12.14.773930

**Authors:** Folami J. Balogun, Blessing K.A. Tabi, Abeeb Adeniyi, Afoluwa F. Akinyinka, Elizabeth T. Akande, Favour T. Martins, Christian Owusu-Nyantakyi, Grebstad Rabbi Amuasi, Agnes Akosua Gyamaah Oclu, Alfred Bortey, Angella Yayra Kampo, Seleem Badmus, Abdulhakeem A. Yusuf, Mazadu Richard Mabari, Farida G. Suleiman, Shuwaram Shettima, Ubong A. Udoh, Bernard Monjol, Victor Joseph, Bashirat A. Olanipekun, Tense Tangkat, Muokolu S. Oluwabunmi, Abayomi Fadeyi, Rasaki A. Raheem, Ifeoma B. Enweani-Nwokelo, Francisca A. Nwankwo, Ushie S. Nkpeh, Dorothy A. Ezeagwuna, Ugochukwu N. Enweani, Ini Adebiyi, Samuel A. Fayemiwo, Igunma A. Jeremiah, Ephraim Ibadin, Samuel Adebudo, Richard Eriamiatoe, Mary A. Alex-Wele, Temitayo O. Oluwole, Charles J. Elikwu, Hilary N. Okunbor, Naa Okaikor Addison, Paul Sekyere-Nyantakyi, Rita Sewornu, Georgina Tetteh-Ocloo, Michaella Sarkodie Addai, Francis K. M. Tetteh, Diana Odai, Olumuyiwa S Alabi, Aaron O. Aboderin, Tochi J. Okwor, Beverly Egyir, David M. Aanensen, Iruka N. Okeke

**Author notes:** Focus: Population structure, Phylogeny, AMR, Virulence, Plasmids, Country comparisons, Transmission clusters.

## Abstract

Neonatal sepsis remains a major cause of morbidity and mortality particularly in low- and middle-income countries. *Klebsiella* species are leading causes, yet genomic epidemiological data from West Africa remain limited, constraining efforts to inform maternal vaccine development.

Blood and cerebrospinal fluid *Klebsiella* isolates recovered from neonates during routine microbiological investigation between 1st September 2024 and 28th February 2026 at 14 sentinel hospitals across Nigeria (n=9) and Ghana (n=5) underwent whole-genome sequencing with species identification, multilocus sequence typing using Kleborate and phylogenetic analysis performed to assess population structure and clustering.

Of 123 isolates, *K. pneumoniae* predominated (105/123, 85.4%) followed by *K. quasipneumoniae* (14/123, 11.4%). The remaining isolates comprised *K. aerogenes* (n=1), *K. variicola* (n=1) and *K. quasivariicola* (n=2). Among 120 *Klebsiella pneumoniae* species complex genomes that passed quality control, 46 sequence types (STs) were identified. ST36 was most frequent (n=17), followed by ST39 and ST530 (n=8 each). Nine STs were shared between countries including global clones, ST147, ST307, ST17, ST15. Resistant determinants were frequent including those associated with gentamicin (*aac(3)-IIa, aac(3)-Iid*, *armA, rmtB*) (86/120, 71.7%), amikacin (*aph(3’)-VI, aac(6’)-Ib-cr*, *armA*, *rmtB*) (72/120, 60.0%), extended-spectrum beta-lactamases (*bla*_CTX-M-15_, *bla*_SHV-12_) (109/120, 90.8%), and carbapenemases (*bla*_NDM-5_, *bla*_NDM-1_, *bla*_OXA-232_, *bla*_OXA-181_) (10/120, 8.3%). Twelve genomic clusters spanning 11 STs comprised 49 isolates (40.8%) from seven sites.

Neonatal bloodstream-associated *Klebsiella* species in Nigeria and Ghana showed substantial genomic diversity, predominantly comprising sentinel-specific lineages. Genomic clustering suggests localized transmission or persistence of related strains, supporting strengthened infection prevention and environmental surveillance to investigate potential transmission pathways.

## Introduction

Mortality in children under-five has declined over the past few decades, but neonatal mortality still accounts for almost 50% of death in this population(Wen et al., 2021). Neonatal sepsis, which is characterized by systemic infection in newborns (≤ 28 days of life), remains a major contributor to this burden, particularly in sub-Saharan Africa, where neonatal mortality rates remain significantly higher than the global average (Founou et al., 2026; Wen et al., 2021). In many resource-constrained settings, this burden is made worse by delayed hospital presentation, limited diagnostic capacities, and poor access to effective antimicrobial therapy. Rising antimicrobial resistance further limits the available treatment options for affected neonates, thereby worsening outcomes (Recommended Antibiotics for Neonatal Sepsis Largely Ineffective in Low-Resource Nations, Study Finds | CIDRAP, 2026.).

Gram-negative bacteria are increasingly implicated in neonatal sepsis, with *Klebsiella* spp. emerging as one of the most important pathogens globally and especially in low- and middle-income countries (Mashau et al., 2022; Sands et al., 2021). Of concern, many neonatal *Klebsiella* isolates now show multidrug resistance, including resistance to WHO-recommended empirical antibiotics and last-line options (Boceska et al., 2023; Wen et al., 2021). Resistance underscores the need for better surveillance, stronger infection prevention and control practice, and more precise understanding of the genomic features that support persistence and spread.

Transmission within neonatal care units is a major part of the problem. A multi-country genomic cluster analysis across 13 countries in Sub-Saharan Africa and South Asia, estimated that over half of the *Klebsiella* spp. causing neonatal sepsis in those settings belong to nosocomial transmission clusters (Odih et al., 2026). Their findings suggest that a substantial proportion of neonatal *Klebsiella* infections are not isolated events but rather are derived from hospital transmission. Genomic characterization of neonatal sepsis-causing *Klebsiella* spp. is important in understanding how treatment guidelines should be modified in the face of increasing antibiotic resistance; detecting outbreak events; modifying and/or intensifying infection prevention and control strategies. In addition, genomic surveillance provides more information about the predominant strains/clonal lineages that promote local and global infection to help inform vaccine targets.

Despite advances in genomic surveillance, population-level genomic data on invasive *Klebsiella* spp. causing neonatal sepsis remain sparse in West Africa. Most of the existing data are either retrospective, single-centre, not geographically representative, and/or phenotype-only based studies (Carlos et al., 2021; Labi et al., 2020; Medugu et al., 2018; Mills et al., 2024; Sands et al., 2021). These studies provide valuable information; however, they fail to provide significant details of molecular epidemiology, transmission events, and resistance mapping of the *Klebsiella pneumoniae* species complex across and within healthcare settings in the West African region. Addressing this gap is essential for defining the local and regional epidemiology of neonatal *Klebsiella* infections and for guiding both public health response and future vaccine or therapeutic strategies.

Therefore, this study applied prospective whole-genome sequencing-based surveillance to elucidate the genomic epidemiology of invasive *Klebsiella* spp. isolated routinely from blood and cerebrospinal fluid of neonates in selected healthcare facilities in Ghana and Nigeria. Specifically, we aimed to describe the population structure, antimicrobial resistance gene carriage, virulence determinants, plasmid carriage, and contribution of nosocomial transmission to the burden of neonatal sepsis.

## Methods

### Ethics

Ethical approval was obtained from relevant institutional review boards or ethics committees in each country before sample collection. In Nigeria, approval was granted by University of Ibadan/University College Hospital, Research Ethics Committee (UI/EC/24/0275). In Ghana, ethical clearance was granted by the Noguchi Memorial Institute for Medical Research (NMIMR) Institutional Review Board (IRB) (NMIMR-IRB CPN 052/21-22). The ethics committees did not require patient-level consent for this lab-based survey.

### Study design

This study was a prospective multi-country surveillance study of *Klebsiella* isolates recovered from bloodstream and cerebrospinal fluid samples of neonates with suspected sepsis in selected healthcare facilities and medical laboratories that perform routine microbiological diagnostic functions and have affiliations with neonatal intensive care units in Ghana and Nigeria.

### Study sites

The participating sentinels in Nigeria included University College Hospital, Ibadan, Oyo state, Nigeria (UCH); Babcock University Teaching Hospital, Ilishan-Remo, Ogun state, Nigeria (BUTH); Obafemi Awolowo University Teaching Hospital, Ile-Ife, Osun state, Nigeria (OAUTH); Nnamdi Azikwe University Teaching Hospital, Nnewi, Anambra state, Nigeria (NAU); University of Calabar Teaching Hospital, Calabar, Cross River state, Nigeria (UCTH); University of Port Harcourt Teaching Hospital, Port Harcourt, Rivers state, Nigeria (UPT); University of Benin Teaching Hospital, Benin, Edo state, Nigeria (UBTH); University of Ilorin Teaching Hospital, Ilorin, Kwara State, Nigeria (UITH); Modibbo Adama University Teaching Hospital, Yola, Adamawa state, Nigeria (MAUTH). The participating sentinels in Ghana included Eastern Regional Hospital, Koforidua, Eastern Region, Ghana (ERH); Ho Teaching Hospital, Ho, Volta Region, Ghana (HTH); MDS Lancet Laboratories, Accra, Greater Accra, Ghana (MDS); 37 Military Hospital, Accra, Greater Accra, Ghana (37MH); Sunyani Teaching Hospital, Sunyani, Bono Region, Ghana (SuTH).

### Sample collection and processing

All blood and cerebrospinal fluid isolates recovered from neonates presumed to have sepsis collected between September 1, 2024 and February 28, 2026 from participating sentinels were sent to reference laboratories in each country. Metadata, including specimen source, date of collection, patient age was collected on a short bespoke form.

At each reference laboratory, isolates were subcultured for purity and phenotypic confirmation of *Klebsiella* spp. was done using the Vitek 2 Compact system in Nigeria (bioMerieux, Marcy-l’Etoile, France) or matrix-assisted laser desorption/ionization time-of-flight mass spectrometry (MALDI-TOF MS) in Ghana to identify *Klebsiella* isolates. Antimicrobial susceptibility testing was performed using Vitek 2 GN cards and Kirby Bauer disk diffusion test in Nigeria and Ghana, respectively and the results interpreted using the Clinical and Laboratory Standards Institute standards. Antimicrobial susceptibility testing results are reported as the susceptible (S), intermediate or susceptible-dose dependent (I/SDD) and resistant (R) categories returned by the testing laboratories and an isolate was regarded as covered by an agent only if it was categorised as susceptible. Phenotypically confirmed *Klebsiella* isolates were then processed for whole genome sequencing.

### Whole genome sequencing and bioinformatics analysis

Genomic DNA was extracted from pure cultures using Promega Wizard ® Genomic DNA Purification Kit in Nigeria and the Qiagen kit in Ghana. DNA libraries were prepared and sequenced using the Illumina and Nanopore platforms. Quality control (QC) and assembly was done using GHRU 1 pipeline (https://gitlab.com/cgps/ghru/pipelines/dsl2/pipelines/assembly) for Illumina short reads and for Oxford Nanopore reads, QC and assembly was done using GHRU 2 pipeline (https://github.com/ghruproject/GHRU-assembly). Isolates that did not belong to *Klebsiella pneumoniae* specie complex or failed assembly QC were excluded from downstream genomic analysis. Following genome assembly, multi-locus sequence types (STs), AMR genes and virulence determinants were identified using Kleborate v3.2.4(Lam et al., 2021) and capsular (K) loci (KL), and O types were identified using Kaptive v3.0 (Lam et al., 2022; Stanton et al., 2025; Wyres et al., 2016). Plasmid incompatibility groups were identified using Plasmidfinder(Carattoli et al., 2014).

Core genome single nucleotide polymorphism (SNP) analysis was done using Snippy (https://github.com/tseemann/snippy) by mapping an appropriate closest match reference determined using Bactinspector (https://gitlab.com/antunderwood/bactinspector). Recombinant regions were identified and removed using Gubbins v3.2.1 (Croucher et al., 2015) to improve phylogenetic inference. A maximum-likelihood phylogeny was reconstructed from the filtered core-genome alignment using IQ-TREE v2.0.3 (Minh et al., 2020) under the GTR+G nucleotide substitution model. Branch support was assessed using 1,000 ultrafast bootstrap replicates and 1,000 SH-like approximate likelihood-ratio test replicates. The phylogenetic trees were visualized and annotated using R, allowing for integration of genomic data with relevant epidemiological metadata. SNP matrix was generated using snp-dists v0.8.2 (https://github.com/tseemann/snp-dists).

Potential nosocomial transmission was assessed by comparing pairwise genomic distances among isolates and these with specimen dates, hospital location, and available clinical metadata. Isolates were considered part of a putative transmission cluster if they were within 15 single nucleotide variants and collected within an eight-week interval of each other. Country and site level comparisons were made to distinguish local transmission from broader regional disseminations. The Shiny web Transmission estimator tool v1 (https://klebsiella.shinyapps.io/transmission_estimator/) was used to visualize transmission clusters and transmission and cluster proportions estimations as described by Odih and colleagues (Odih et al., 2026).

### Statistical analysis

Sequence type (ST) diversity was assessed by country and sampling site using multilocus sequence typing profiles. For each geographic group, number of isolates (N), ST richness (S), Shannon diversity, Simpson diversity, effective number of STs at diversity orders q=1 and q=2, and Pielou’s evenness were calculated from observed ST frequencies. Shannon and Simpson diversity were used to account for both ST richness and relative abundance of STs, while Pielou’s evenness assessed the uniformity of ST distribution. Evenness was not calculated for groups containing a single ST. Diversity metrics were calculated for overall Nigeria and Ghana populations and separately for each sampling site. Because several sites had small sample sizes, particularly those with fewer than five isolates, site-level diversity estimates were interpreted descriptively rather than used for formal statistical comparisons.

Associations between plasmid replicons and AMR phenotypes were assessed using two-sided Fisher’s exact tests on 2 × 2 contingency tables. Odds ratios (ORs) and 95% confidence intervals (CIs) were calculated using the Woolf method, with a Haldane–Anscombe correction of 0.5 applied to tables containing zero cells. P-values from all 72 replicon–AMR comparisons were adjusted for multiple testing using the Benjamini–Hochberg false discovery rate (FDR) procedure, with q < 0.05 considered statistically significant. Analyses were performed in Python using SciPy and statsmodels.

### Data management

Clinical and laboratory data were de-identified before analysis. WGS data for this study have been deposited under the BioProject accession number ERA37863609 for the isolates from Nigeria and PRJNA1567469 for the Ghana isolates. Sample level accession information, together with associated clinical and source data, and WGS-derived typing data, is provided in Supplementary Table 2.

## Results

A total of 123 *Klebsiella* spp. isolate were recovered across the two countries within the 18-month study period. Of these, 23.6% (n = 29) isolates were obtained from 5 participating sites in Ghana and 76.4% obtained from 9 sites in Nigeria (n = 94). *K. pneumoniae* was the most abundant species accounting for 85.4% (n = 105) of the total *Klebsiella* genomes and detected in all 14 sites. Other *Klebsiella* spp. recovered include *K. quasipneumoniae* (n=14, 10.7%) detected in 4/14 sites, *K. quasivariicola* (n=2, 1.6%), *K. variicola* (n=1, 0.8%) and *K. aerogenes* (n=1, 0.8%) (Fig 1A) detected in 1/14 sites each. Overall, number of isolates recovered per site ranged between 1 to 27 with only four out of the 14 sites sending >10 isolates, three of which were from Nigeria: UCTH (n = 27), BUTH (n = 24), UITH (n = 15) and one, ERH (n = 12), from Ghana (Suppl. Table 1, Fig 1B). UCH and UCTH had the highest species diversity with three different species including *K. pneumoniae* (n = 5), *K. quasivariicola* (n = 2) and *K. variicola* (n = 1) detected in UCH and *K. pneumoniae* (n = 22), *K. quasipneumoniae* (n = 4) and *K. aerogenes* (n = 1) in UCTH. UITH, UBTH and SuTH all had both *K. pneumoniae* and *K. quasipneumoniae* detected while the rest of the sites had only *K. pneumoniae* detected.

**Figure 1:**
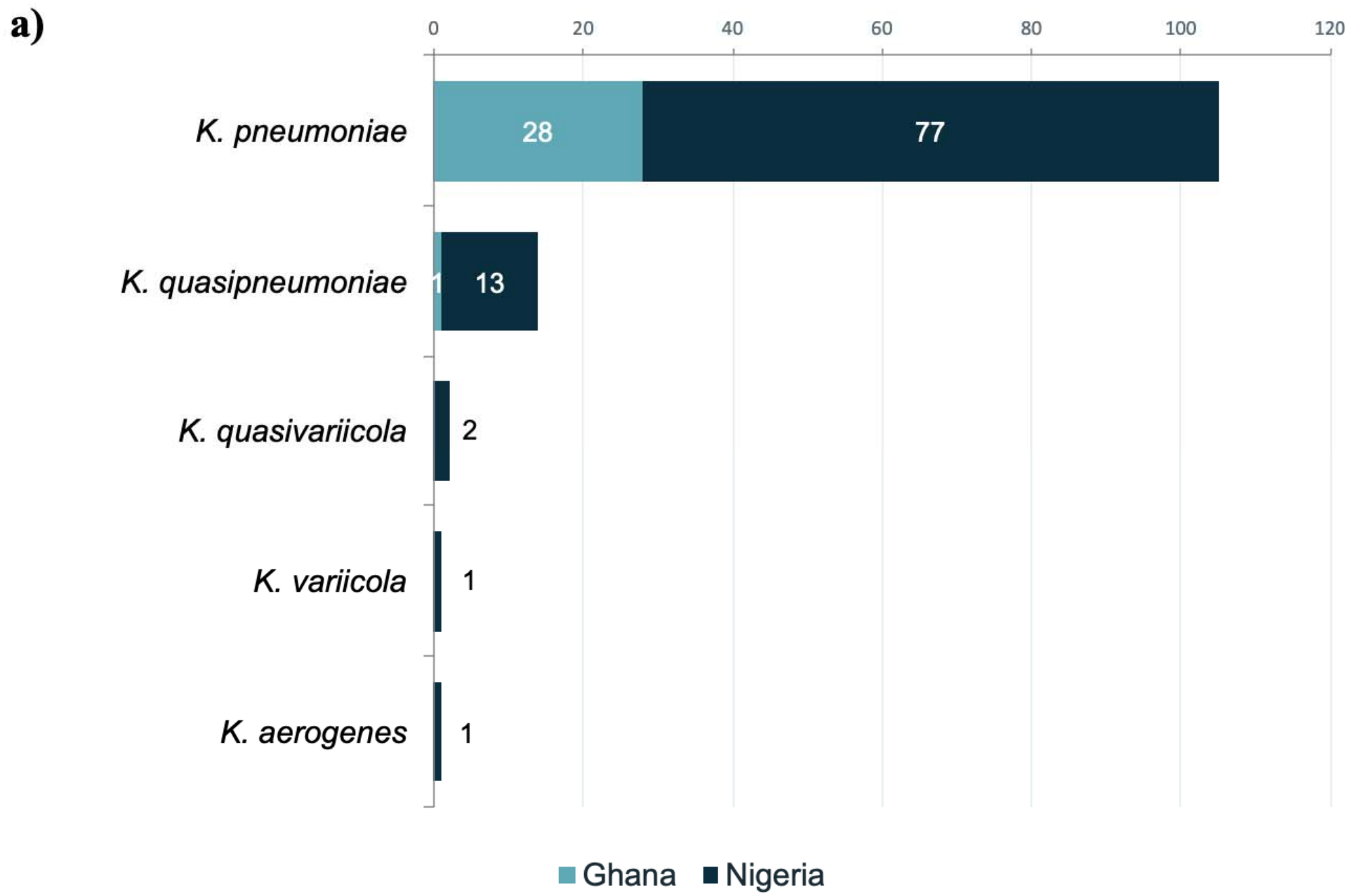
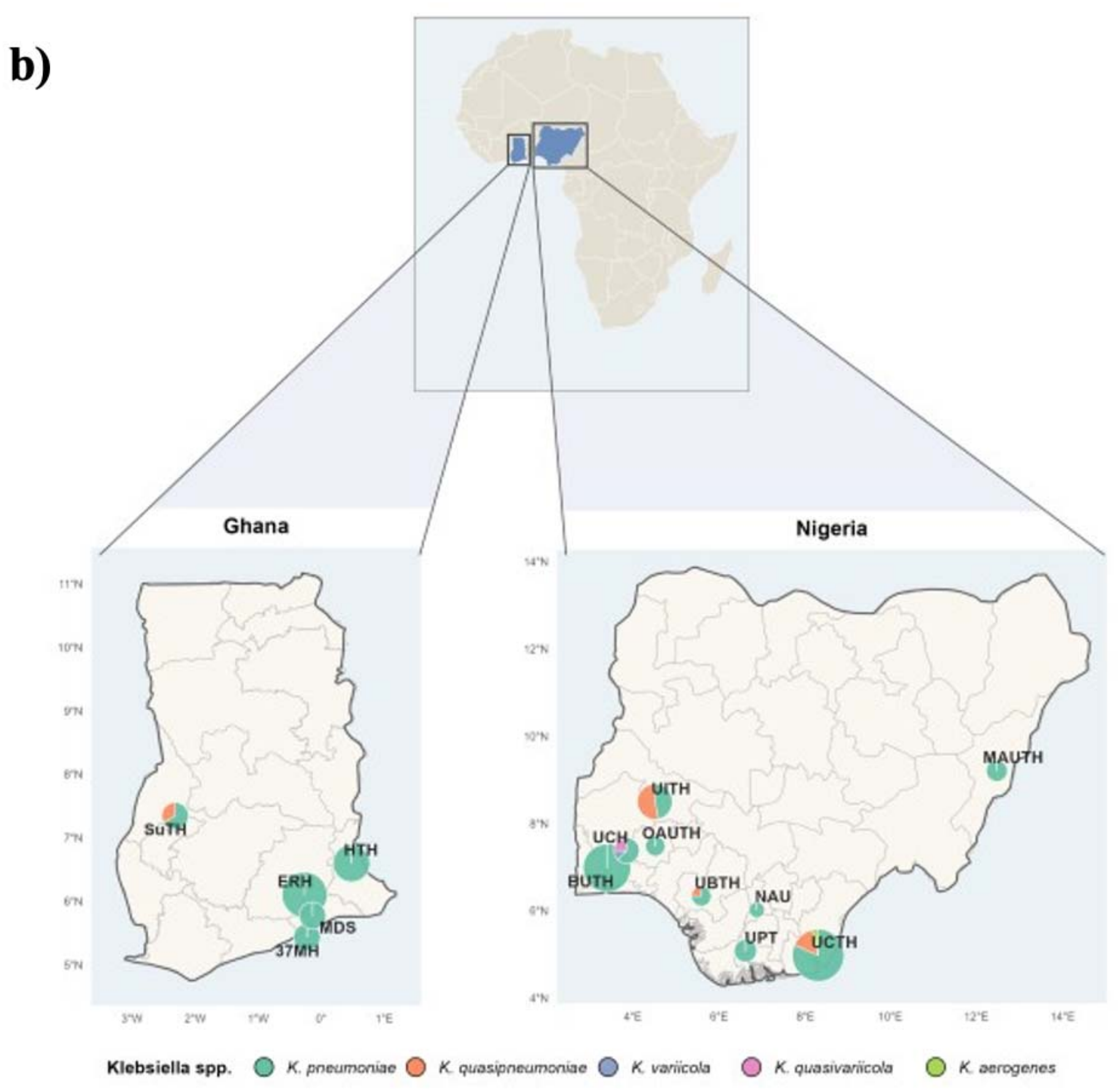
The distribution of neonatal *Klebsiella* spp. isolates obtained during the study period. (a) Bar chart showing the distribution of 123 *Klebsiella* isolates across different species. (b) African map showing the 14 participating sites in Nigeria and Ghana and *Klebsiella* spp. distribution across each site. Pie size is proportionate to total number of genomes per site.

### Genomic epidemiology of *Klebsiella pneumoniae* species complex

The single *K. aerogenes* isolate which does not belong to the *Klebsiella pneumoniae* species complex alongside two isolates that failed QC; 1 from Ghana (L7001_STH_S168 which had a genome size >9 MBp) and 1 from Nigeria (S_ILO_25_506 which had a genome size <3.2 MBp) were excluded from downstream analysis.

Among the remaining 120 genomes, a total of 46 unique *Klebsiella pneumoniae* species complex STs were detected (Fig 2). Nine of these (ST147, ST15, ST17, ST307, ST45, ST39, ST530, ST1552 and ST13) were detected at least once in both countries while the remaining 37 STs were only detected in one (Fig 2). Twenty-one STs were only detected once, 16 from Nigeria sites and 5 from hospitals in Ghana. This study found 39 and 16 distinct STs in isolates from Nigeria (n=92) and Ghana (n=28) respectively (Suppl. Table 2). ST36 was most commonly detected ST (n=17/120, 14.1%), this was followed by ST39 and ST530 (n = 8/120, 6.7% each). ST39 and ST15 were the most distributed, found across 4 sites. Other recurrent *K. pneumoniae* lineages included ST1552 (6/120, 5.0%), ST13 (6/120, 5.0%), ST15 (5/120, 4.2%), and ST17, ST147 and ST313 (4/120, 3.3% each). The remaining STs were represented by ≤2 isolates. Four distinct STs were detected amongst *K. quasipneumoniae*: ST334-1LV (n = 7/12), ST6130 (n = 3/12), ST488-1LV (n = 1/12), ST1318 (n = 1/12). For *K. variicola* and *K. quasivariicola*, only one ST each was detected; ST368-3LV (n = 1) and ST3897 (n = 2) respectively.

**Figure 2:**
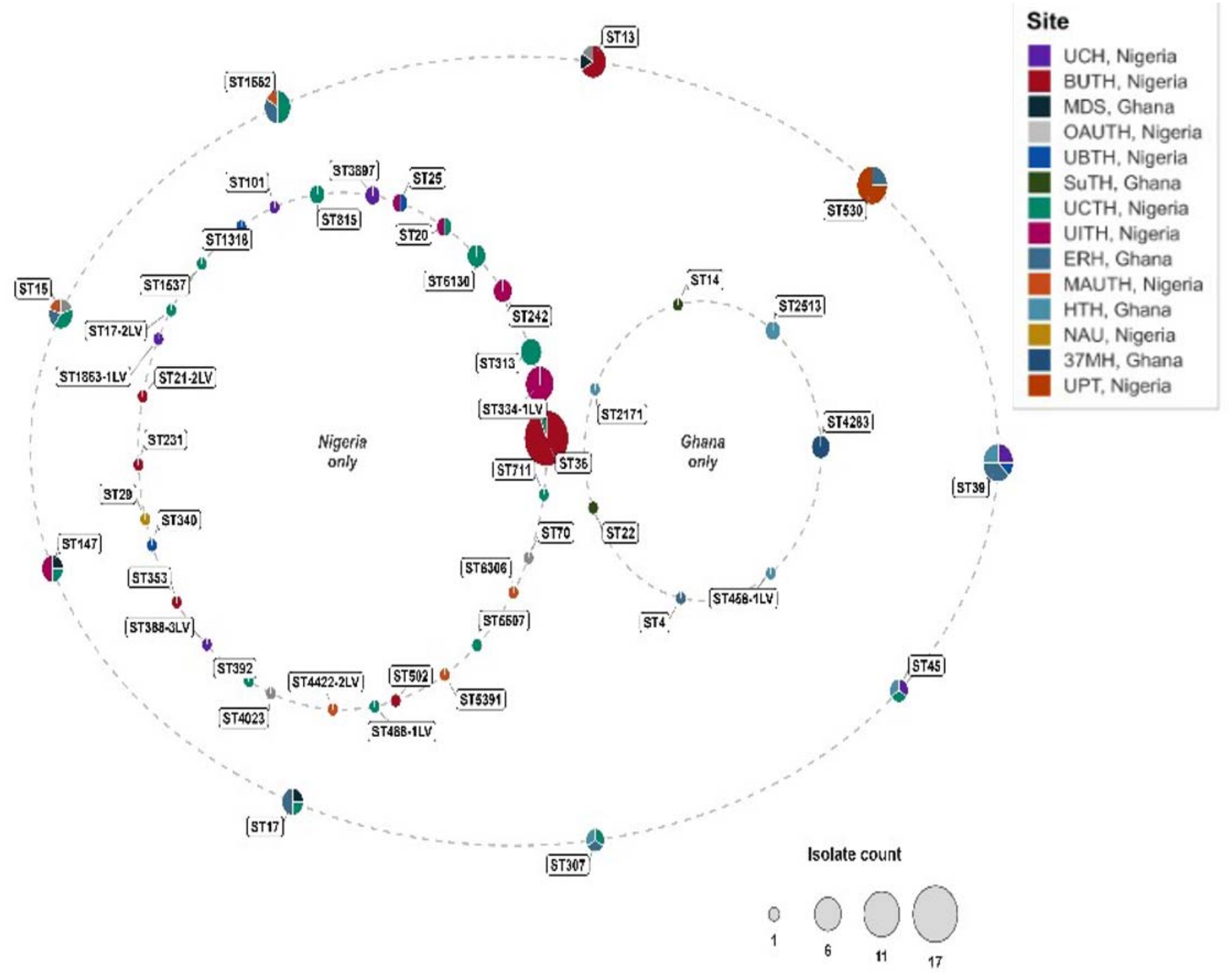
Sequence type (ST) distribution of neonatal bloodstream infection-associated *Klebsiella pneumoniae* species complex isolates. The ring shows country spread: The inner rings represent STs found only in one country while STs in the outer ring are STs present in both Ghana and Nigeria. Node size represents isolate count and the colors of the nodes indicate the sites where those STs are detected.

Marked differences in ST composition were observed between individual sites (Fig 2). BUTH was strongly dominated by ST36, which accounted for 16 of 24 isolates (66.7%), with ST13 representing a further four isolates. In contrast, UCTH exhibited a much broader ST distribution, with 17 distinct ST designations among 26 isolates, including recurrent ST313 (n=4), ST1552 (n=3), ST6130 (n=3) and ST15 (n=2). UITH was characterized by repeated recovery of ST334-1LV (7/14, 50.0%) and ST242 (3/14, 21.4%), whereas UPT was exclusively represented by ST530 (6/6). Similarly, the three isolates from 37MH were all ST4283. These distributions indicate pronounced differences in lineage composition between hospitals rather than a uniform ST distribution across the study population.

The overall ST diversity was high, with a Shannon diversity index of 3.41 and Simpson diversity index of 0.95. Diversity was higher among isolates from Nigeria (Shannon diversity (H’) = 3.3; Simpson diversity (1-D) = 0.94) than among those from Ghana (H” = 2.61; 1-D = 0.913), although the lower diversity in Ghana should be interpreted in the context of its smaller sample size (n=28) (Suppl. Table 3). Across sites, ST diversity varied significantly with H’ between 0 for sites with only one ST detected (NAU, UPT, 37MH) and 2.685 for UCTH (Pielou’s evenness (J) = 0.948) (Suppl. Table 3). UCH and HTH also demonstrated relatively high evenness (J = 0.967 for both), despite having fewer isolates than UCTH. BUTH showed a contrasting pattern, although six STs were detected, its Shannon diversity was lower (H′ = 1.099) and Pielou’s evenness was 0.613, reflecting the marked predominance of ST36. Sites with very small sample sizes, including NAU (n=1), MDS (n=3), 37MH (n=3) and SuTH (n=2), showed limited interpretability of diversity estimates because observed richness is highly sensitive to sampling intensity.

A total of 38 distinct K loci (KL) and 10 O types were identified across the 120 isolates, reflecting broad surface antigen diversity. KL102 was the most prevalent K locus (20/120, 16.7%), driven primarily by its near-uniform carriage in ST36 (16/17 isolates) and additionally shared by ST307 and one ST147 isolate; KL62 was second most frequent (11/120, 9.2%), predominantly associated with ST530 (all six Nigeria UPT isolates) and ST39, while KL2 (9/120, 7.5%) was distributed across ST25, ST39, ST17, and ST14 (Suppl. Table 2). The O antigen landscape was less diverse but not uniform: O1-group antigens (O1αβ,2α; O1αβ,2β; O1αβ,2γ combined) were the most prevalent, present in 59 isolates (49.2%), followed by O2 antigens (O2α + O2β) in 35 isolates (29.2%), with O4, O5, O13, O3αβ, and O3γ accounting for the remainder.

### Antimicrobial resistance and virulence-associated determinants

Genomic analysis of *K. pneumoniae* species complex revealed widespread antimicrobial resistance genes among isolates recovered from neonates. The majority of isolates (110/120, 91.6%) were multidrug-resistant (MDR) (i.e. at least one resistant gene in three different classes). The median number of acquired resistance genes per isolate was 10 (range 0-23), and the mean number of resistance classes was 7.1 (range 0-11), reflecting a high overall resistance burden across both countries. Isolates from Ghana exhibited a universally high MDR prevalence (28/28, 100%), compared with 89.1% (82/92) in Nigeria. Eight isolates (6.7%), all from Nigeria, harboured no acquired resistance genes and belonged to uncommon or singleton STs including *K. pneumoniae* (n=5) isolates belonging to ST4422-2LV, ST6306, ST1537, ST5507, ST29; the *K. quasivariicola* (n=2) isolates and the only *K. variicola* isolate.

The AMR profile was examined in relation to antibiotic classes in WHO guidance for neonatal sepsis: aminoglycosides (gentamicin, with amikacin as an alternative), third-generation cephalosporins (cefotaxime, ceftriaxone), and carbapenems (meropenem), the last as a Watch-group option for resistant infection (World Health Organization, 2024; Zanichelli et al., 2023).

Genetic determinants of gentamicin resistance were identified in 86 of 120 isolates (71.7%), with a much higher prevalence amongst Ghana isolates (27/28, 96.4%) compared to Nigeria isolates (59/92, 64.1%). Amikacin resistance determinants were detected in 72 isolates overall (60.0%), with a higher proportion of carriage amongst Ghana isolates (21/28, 75.0%) compared to Nigeria isolates (51/92, 55.4%). Concurrent resistance gene carriage to both aminoglycosides was present in 55 isolates (45.8%), with substantially higher rates in Ghana isolates (21/28, 75.0%) compared to Nigeria isolates (34/92, 37.0%). The dominant mechanism of aminoglycoside resistance was enzymatic modification. *aac(6’)-Ib-cr*, encoding a bifunctional acetyltransferase conferring resistance to both aminoglycosides and ciprofloxacin, was the most prevalent aminoglycoside resistance gene (69/120, 57.5%), and was more frequent among Ghana isolates (21/28, 75.0%) than Nigeria isolates (47/92, 51.1%), consistent with the higher observed gentamicin and dual aminoglycoside resistance rates in Ghana. Seven isolates (5.8%) harboured 16S rRNA methyltransferases conferring high-level, pan-aminoglycoside resistance not amenable to any clinically available aminoglycoside: *armA* was detected in four isolates (one ST45 from UCH Nigeria, one ST13 and two ST15 from OAUTH Nigeria, and ERH Ghana), and *rmtB* in three isolates (ST101 from UCH Nigeria, ST307 from UCTH Nigeria, and ST147 from MDS Ghana). Critically, all six of these isolates co-carried carbapenemase genes (*bla*_NDM-1_, *bla*_NDM-5_, or *bla*_OXA-232_), identifying them as isolates against which both first-line and third-line treatment options are simultaneously compromised (Fig 3).

**Figure 3:**
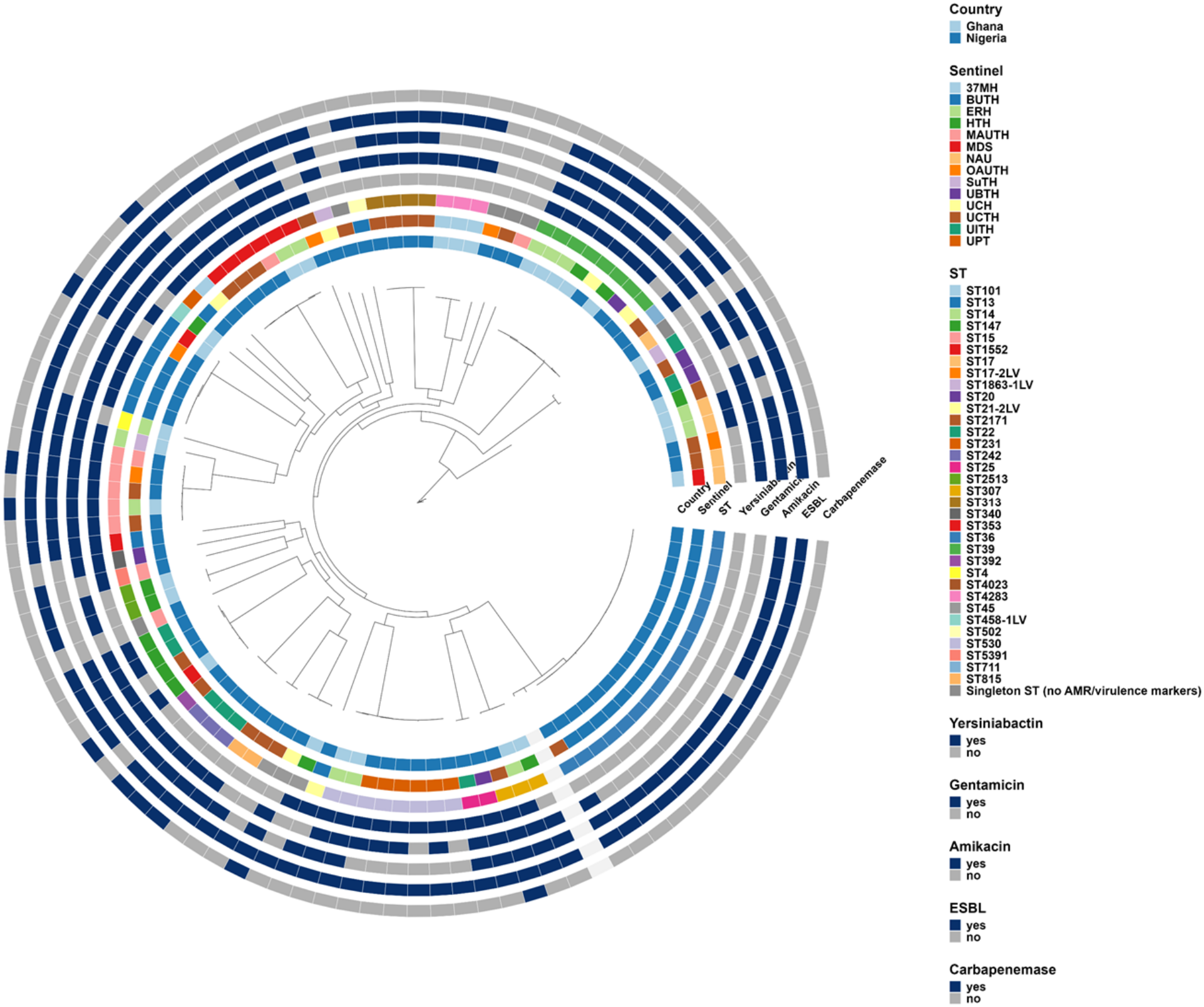
Core genome phylogeny of the 105 *Klebsiella pneumoniae* isolates. The Yes/No ring represent presence or absence of yersiniabactin locus, gentamicin resistant gene determinants: *aac(3)-IIa, aac(3)-Iid*, *armA, rmtB*; amikacin resistant gene determinants*: aph(3’)-VI, aac(6’)-Ib-cr*, *armA*, *rmtB*; extended spectrum beta-lactamase (ESBL) genes: *bla*_CTX-M-15_, *bla*_SHV-12_; and carbapenemase genes: *bla*_NDM-5_, *bla*_NDM-1_, *bla*_OXA-232_, *bla*_OXA-181_.

ESBL production was near-universal in this collection, identified in 109 of 120 isolates (90.8%). Prevalence was 100% in Ghana (28/28) and 88.0% in Nigeria (81/92), with all 28 Ghana isolates harbouring an ESBL gene. *bla*_CTX-M-15_ was the exclusive ESBL gene detected across all 109 ESBL-positive isolates, with *bla*_SHV-12_ additionally co-detected in three isolates. The eleven ESBL-negative isolates were exclusively from rare singleton STs restricted to Nigeria. Notably, *K. quasipneumoniae* was uniformly ESBL-positive (12/12, 100%) (Suppl. fig 1), while the two *K. quasivariicola* isolates were ESBL-negative.

Carbapenemase production was identified in 10 of 120 isolates (8.3%), distributed proportionally between Nigeria (8/92, 8.7%) and Ghana (2/28, 7.1%). The carbapenemase genes identified were restricted to those encoding NDM metallo-beta-lactamase family and OXA-48-like enzymes. *bla*_NDM-5_ was the predominant carbapenemase gene, detected in six isolates: three ST242 isolates from UITH Nigeria, one ST101 isolate from UCH Nigeria, one ST307 isolate from UCTH Nigeria, and one ST147 isolate from MDS Ghana. *bla*_NDM-1_ was identified in four isolates: two ST15 from ERH Ghana and OAUTH Nigeria, ST45 from UCH Nigeria, and ST13 from OAUTH Nigeria. Both Ghana carbapenemase producers co-harboured dual carbapenemases: the ST147 isolate from MDS Ghana carried *bla*_NDM-5_ together with *bla*_OXA-181_, and the ST15 isolate from ERH Ghana co-carried *bla*_NDM-1_ and *bla*_OXA-232_. All ten carbapenemase-producing isolates carried resistance across 8–11 antimicrobial classes, representing the most extensively drug-resistant isolates in the cohort.

Among the classical virulence-associated loci screened, the gene encoding yersiniabactin siderophore (*ybt*) was the only virulence determinant detected in this collection, identified in 50 of 120 isolates (41.7%). Yersiniabactin gene prevalence was markedly higher in Ghana (17/28, 60.7%) than in Nigeria (33/92, 35.9%), indicating a higher background burden of virulence-associated clones in Ghana neonatal units. Yersiniabactin gene carriage was strongly ST-associated. It was universally present in ST530 (8/8), ST1552 (6/6), ST15 (5/5), ST147 (4/4), and ST25 (2/2), and highly prevalent in ST39 (7/8) and ST13 (5/6). In contrast, the numerically dominant clone ST36 (n=17) was yersiniabactin-negative in all isolates, as were all ST313 (4/4), ST334-1LV (7/7), ST4283 (3/3), ST6130 (3/3), and ST242 (3/3) isolates. Colibactin, aerobactin, salmochelin, and *RmpADC* were not detected in any isolate, confirming the absence of the hypervirulent phenotype characteristic of classical hypervirulent *K. pneumoniae* lineages in this collection.

### Phenotypic antimicrobial susceptibility and concordance with resistance genotype

Phenotypic antimicrobial susceptibility testing (AST) results were available for 118 of the 120 *K. pneumoniae* species complex isolates (two isolates from Nigeria had no AST data because they could not be revived). Antimicrobial panels differed between the two testing laboratories and not every agent was tested against every isolate

All 50 isolates tested against ampicillin were resistant, as expected for *Klebsiella* species, so the activity of the WHO-recommended first-line regimen (ampicillin plus gentamicin) depends on gentamicin alone (Suppl. Table 4). Gentamicin resistance was detected in 86/118 isolates (72.9%), and was more frequent in Ghana (27/28, 96.4%) than in Nigeria (59/90, 65.6%). Only 29/118 isolates (24.6%) were gentamicin-susceptible, and 13 of these were ST36 (13/16 ST36 isolates tested). Resistance to the third-generation cephalosporins used as second-line therapy was near-universal. Ceftriaxone resistance was found in 106/116 isolates (91.4%; Nigeria 78/88, 88.6%; Ghana 28/28, 100%) and cefotaxime resistance in all 30 isolates tested (28 from Ghana, two from Nigeria). No isolate was susceptible to cefotaxime or ceftazidime (ceftazidime: 38/50 resistant, 12/50 intermediate). Cefepime resistance was lower (77/118, 65.3%; a further 10 isolates were I/SDD) and piperacillin–tazobactam resistance was 51/115 (44.3%). Amikacin, the second-line aminoglycoside alternative, retained activity against 96/118 isolates (81.4%). Meropenem resistance was found in 11/116 isolates (9.5%), ertapenem resistance in 8/90 (8.9%) and imipenem resistance in 9/90 (10.0%). Resistance to the first- and second-line options co-occurred. Every gentamicin-resistant isolate was also resistant to ceftriaxone or cefotaxime (86/118, 72.9%; Nigeria 59/90, 65.6%; Ghana 27/28, 96.4%), and a further 19 isolates (16.1%) were gentamicin-susceptible but resistant to third-generation cephalosporins. Among the 86 isolates resistant to both, amikacin remained active in 64 (74.4%).

Phenotypic results agreed closely with resistance genotype for the agents that make up the WHO-recommended regimens, with some exceptions (Table 1). Detection of a gentamicin-resistance gene predicted gentamicin resistance with 95.8% concordance (113/118). Three isolates (two from Nigeria, one from Ghana) were gentamicin-resistant with no gentamicin-resistance gene detected, and two (one from each country) carried *aac(3)-IIa* but tested susceptible. Carriage of an ESBL gene (all of which were *bla*_CTX-M-15_) predicted ceftriaxone resistance in 113/116 isolates (97.4%). Two ceftriaxone-resistant isolates (ST340 and ST392, both from Nigeria) were ESBL-negative, and one *bla*_CTX-M-15_-positive ST45 isolate was ceftriaxone-susceptible. All 50 isolates tested against ceftazidime were non-susceptible and all were ESBL-positive. Of the ten carbapenemase-positive isolates, nine were meropenem-resistant, including all eight from Nigeria, which were also resistant to ertapenem and imipenem. The exception was an ST147 isolate from MDS, Ghana, carrying *bla*_NDM-5_ and *bla*_OXA-181_, which was categorised as meropenem-susceptible.

**Table 1:** Concordance between phenotypic resistance and resistance genotype for WHO-recommended neonatal sepsis regimens.

| **Phenotype vs. genotype** | **N** | **Concordant, n (%)** | **Sensitivity, %** | **Specificity, %** | **R without gene / gene without R** |
|---|---|---|---|---|---|
| Gentamicin vs. gentamicin-resistance genes | 118 | 113/118 (95.8) | 96.5 | 93.8 | 3 / 2 |
| Amikacin vs. any amikacin-resistance gene [*aph(3')-VI*, *aac(6')-Ib-cr*, *armA*, *rmtB*] | 118 | 58/118 (49.2) | 100.0 | 44.4 | 0 / 60 |
| Amikacin vs. 16S rRNA methyltransferase genes (*armA*, *rmtB*) | 118 | 113/118 (95.8) | 60.0 | 99.1 | 4 / 1 |
| Ceftriaxone vs. ESBL gene (*bla*<sub>CTX-M-15</sub>) | 116 | 113/116 (97.4) | 98.1 | 90.0 | 2 / 1 |
| Meropenem vs. carbapenemase gene | 116 | 113/116 (97.4) | 81.8 | 99.0 | 2 / 1 |

Phenotypic resistance (R) is the reference; isolates categorised as I/SDD or S were treated as not resistant. Sensitivity, proportion of phenotypically resistant isolates in which the genotype was detected; specificity, proportion of non-resistant isolates in which it was absent. N differs between rows because not all agents were tested in all isolates.

In addition, two ST39 isolates from Ghana were meropenem-resistant with no carbapenemase gene or porin disruption detected. Amikacin showed the weakest agreement between genotype and phenotype (Table 1). Amikacin-resistance determinants (*aph(3’)-VI, aac(6’)-Ib-cr, armA, rmtB*) were detected in 72/120 isolates (60.0%), yet only 10/118 (8.5%) were phenotypically resistant. However, detection of the 16S rRNA methyltransferase genes *armA* or *rmtB* was highly specific for amikacin resistance (99.1%) and identified 6 of the 10 resistant isolates. The remaining four amikacin-resistant isolates carried *aac(6’)-Ib-cr* together with *aac(3)-IIa* but no methyltransferase gene, and one methyltransferase-positive isolate (*rmtB*, the ST147 isolate from MDS, Ghana) was amikacin-susceptible.

### Plasmid replicon profiles and associations with antimicrobial resistance

Plasmid replicons were detected in 118 of 120 isolates (98.3%); the two isolates with no detectable replicons were both from MAUTH Nigeria (ST4422-2LV and ST6306). Notably, these two isolates were also among eight fully susceptible, zero-resistance-class isolates identified in the preceding analysis. A total of 28 distinct replicon types were identified across 456 individual replicon hits, spanning the IncF, IncH, IncR, IncX, IncY, IncN, IncQ, and Col incompatibility families (Suppl. Fig 2). The median number of replicons per isolate was 3 (mean 3.8; range 0–11, with Ghana isolates carrying a modestly higher median replicon burden (median 4.0, mean 4.1) than Nigeria isolates (median 3.0, mean 3.7), consistent with the higher overall resistance gene burden observed in isolates from Ghana. Fifteen isolates (12.5%) harboured seven or more replicon types simultaneously; all 15 were MDR, 13 were ESBL-positive, and 13 were gentamicin-resistant, indicating that high replicon multiplicity is strongly associated with multidrug resistance in this cohort. The IncF family was overwhelmingly dominant, detected in 115 of 120 isolates (95.8%), encompassing multiple co-resident replicon subtypes per isolate. The IncH family (primarily IncHI1B) was present in 51 isolates (42.5%), IncR in 43 (35.8%), and IncX in five isolates (4.2%). Col-type small mobilisable elements were widely distributed, present in combination across 49 isolates (40.8%) as Col440I, with additional Col variants (ColRNAI, Col440II, ColpVC, Col(MG828), Col(MGD2), ColKP3, Col156) detected at lower frequencies.

IncFIB(K) showed the broadest distribution across the population, occurring in 39 STs and three *Klebsiella* species, while IncHI1B and IncR were each detected across 19 STs (Fig 4). The major replicons were not restricted to individual STs; however, some showed notable enrichment within particular lineages. For example, IncFIB(K) and IncHI1B were particularly frequent among ST36, whereas Col440I was prominent among ST13 and ST313, and IncFII(K) was frequently observed among ST530, ST13 and ST39. This pattern indicates substantial overlap between plasmid replicon distribution and bacterial population structure, while also demonstrating that the major replicons occur across multiple unrelated STs.

**Figure 4:**
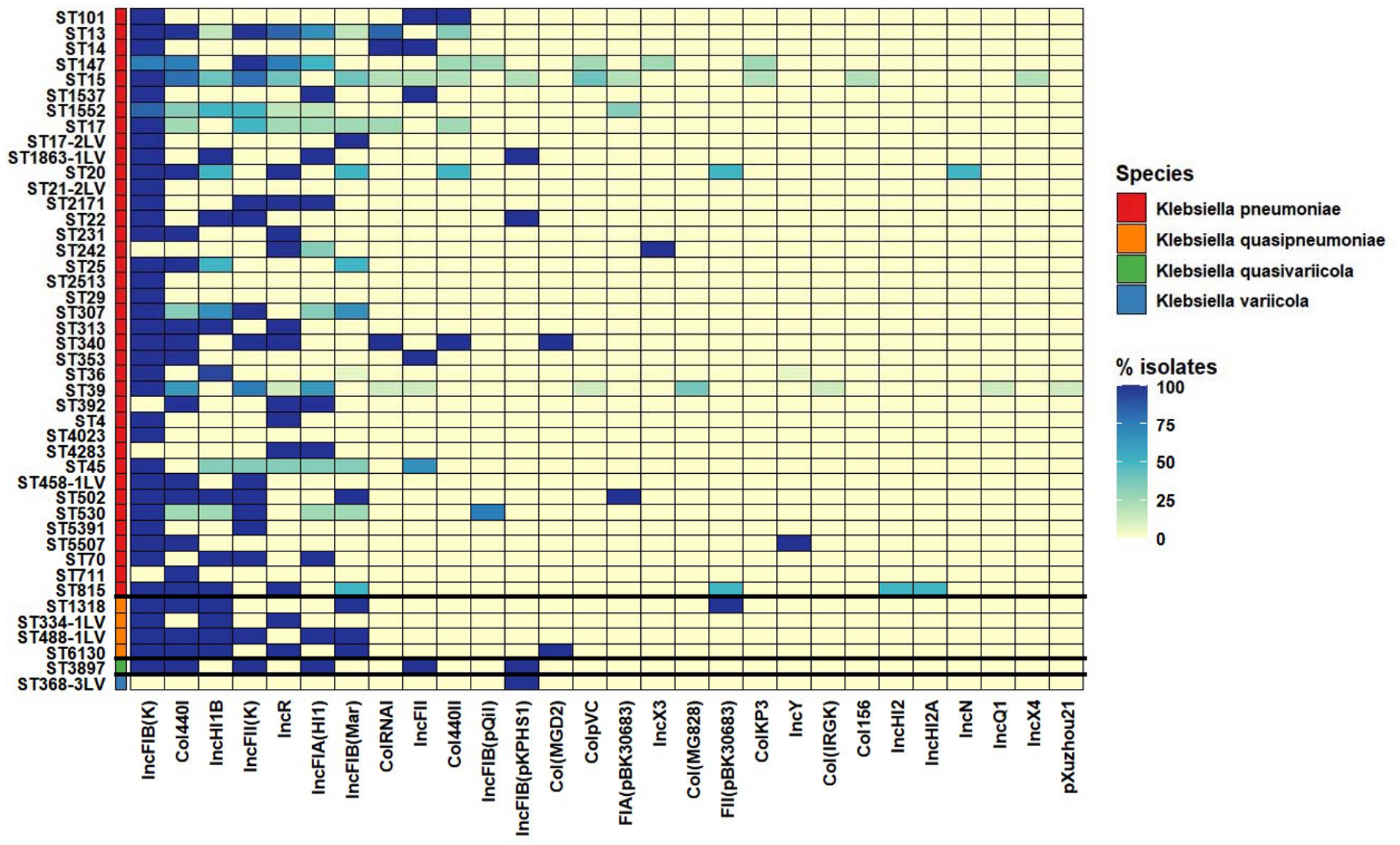
Plasmid replicon distribution of *Klebsiella pneumoniae* species complex across different species and sequence types (ST).

To investigate whether specific plasmid replicon types are associated with clinically relevant resistance genotypes, we tested all pairwise combinations of replicon presence and resistance gene carriage to gentamicin and amikacin, extended-spectrum β-lactam (ESBL) production, and carbapenemase production using two-sided Fisher’s exact tests on 2 × 2 contingency tables (72 tests in total; Suppl. Table 5). Fifteen replicon–resistance combinations were nominally associated (uncorrected p < 0.05). After Benjamini–Hochberg false discovery rate (FDR) correction across all 72 tests, four associations remained significant at q < 0.05 (Suppl. Table 5). The IncR replicon was strongly associated with gentamicin resistance gene carriage (OR 14.58, 95% CI 3.29–64.68; q = 4.2 × 10 ), as were the Col440I (OR 6.08, 95% CI 2.15–17.17; q = 4.8 × 10⁻³) and IncFIB(Mar) (OR 20.61, 95% CI 1.21–351.50; q = 1.5 × 10⁻²) replicons. In addition, the IncX3 replicon showed a very strong association with carbapenemase production (OR 146.67, 95% CI 6.93–3105.20; q = 9.2 × 10 ). All other nominally significant associations did not withstand FDR correction, including IncFIB(K)–ESBL (q = 0.146), IncFIB(Mar)–carbapenemase (q = 0.125), and IncHI1B–ESBL (q = 0.155).

### Transmission cluster analysis

Transmission cluster analysis was performed on 120 isolates with complete genomic data using a dual threshold of ≤ 15 SNPs and a temporal window of ≤ 8 weeks, applied within sequence type and hospital sites to define putative nosocomial transmission events. Across the full cohort, 12 discrete transmission clusters were identified, encompassing 49 of 120 isolates (cluster proportion, 40.8%) and spanning 11 distinct STs across seven sites in both Nigeria (5) and Ghana (2) (Fig 5A). Excluding the index case from each cluster, 37 isolates (transmission proportion, 30.8%) represented putative secondary transmission events.

**Figure 5:**
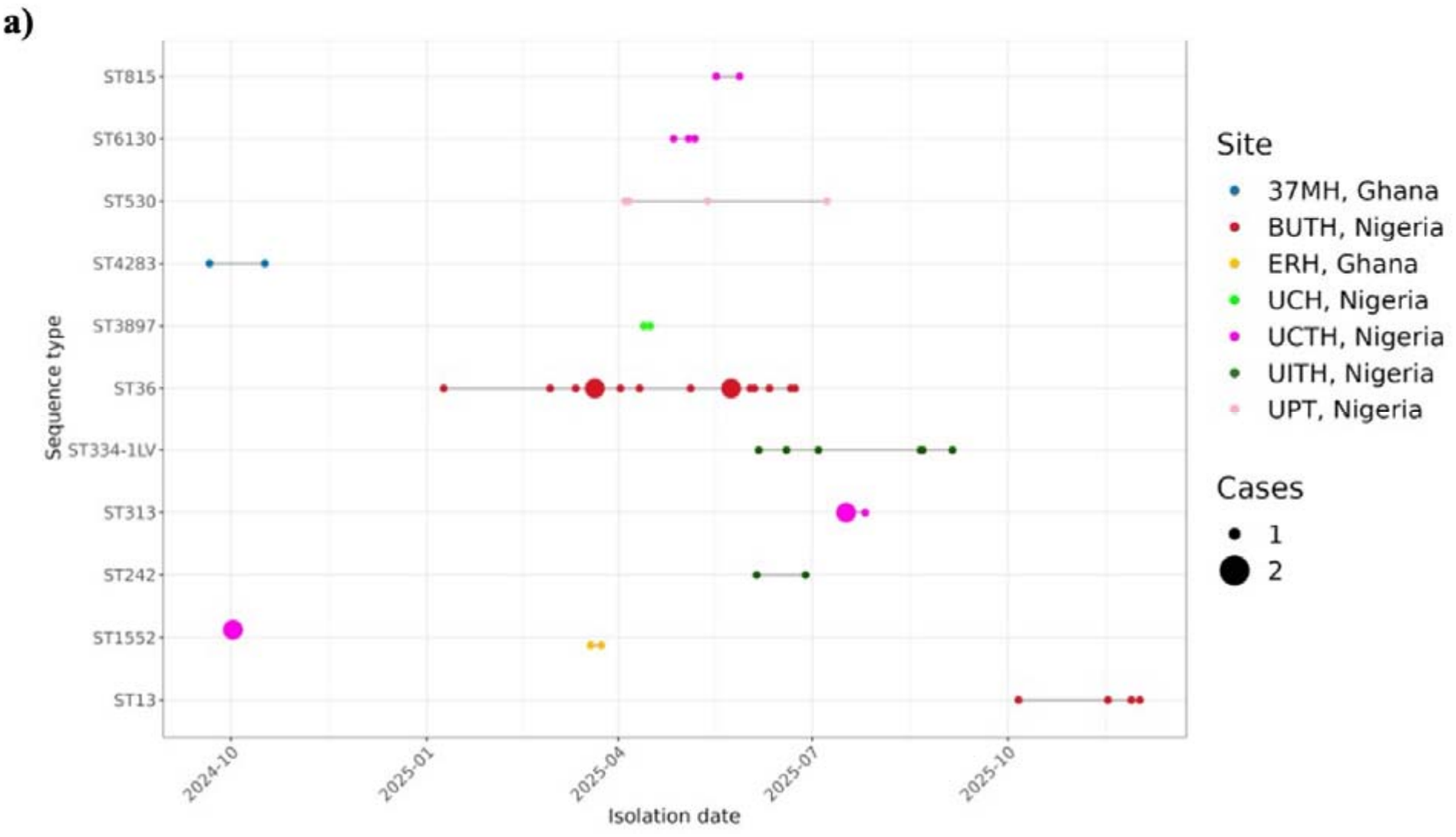
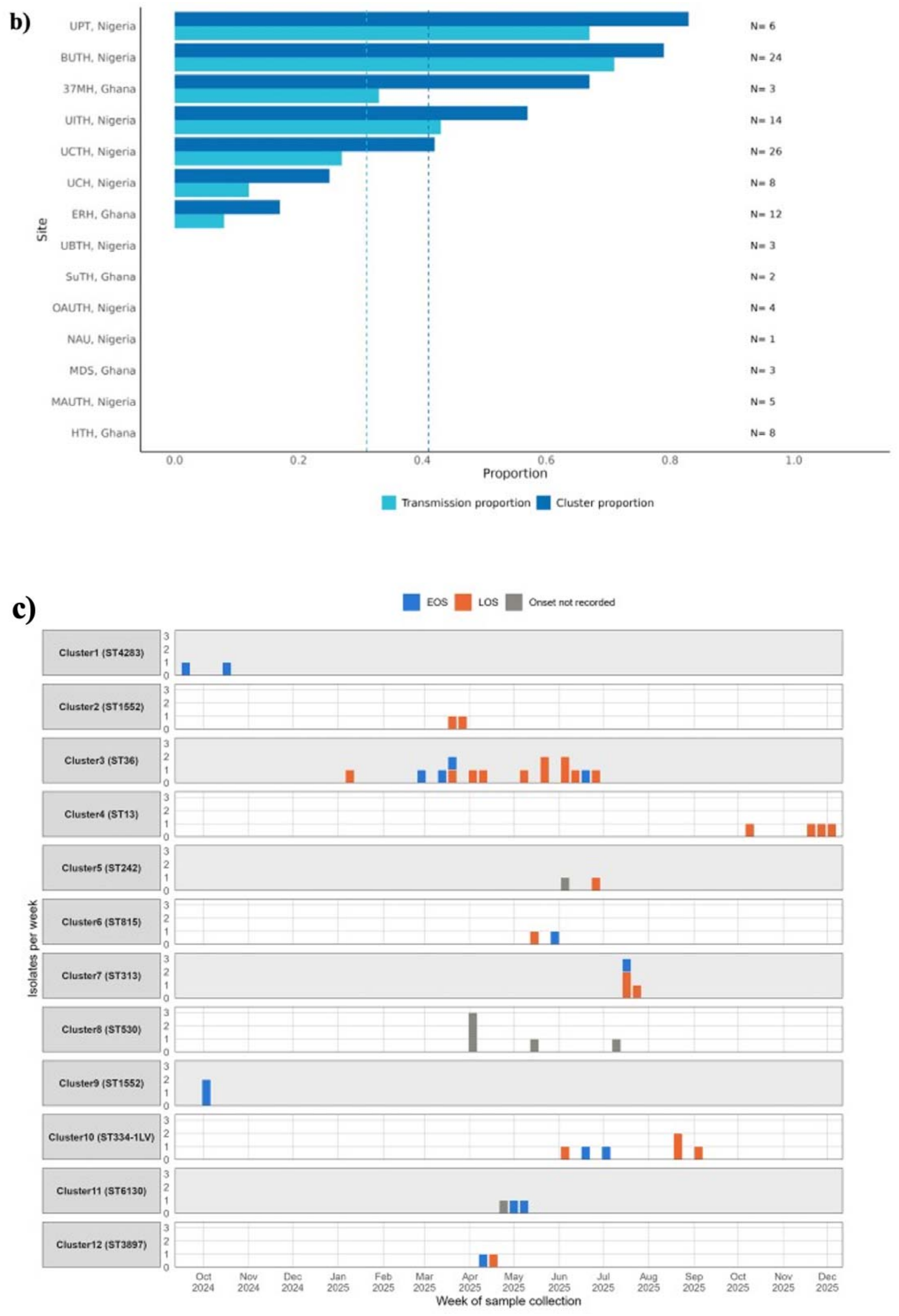
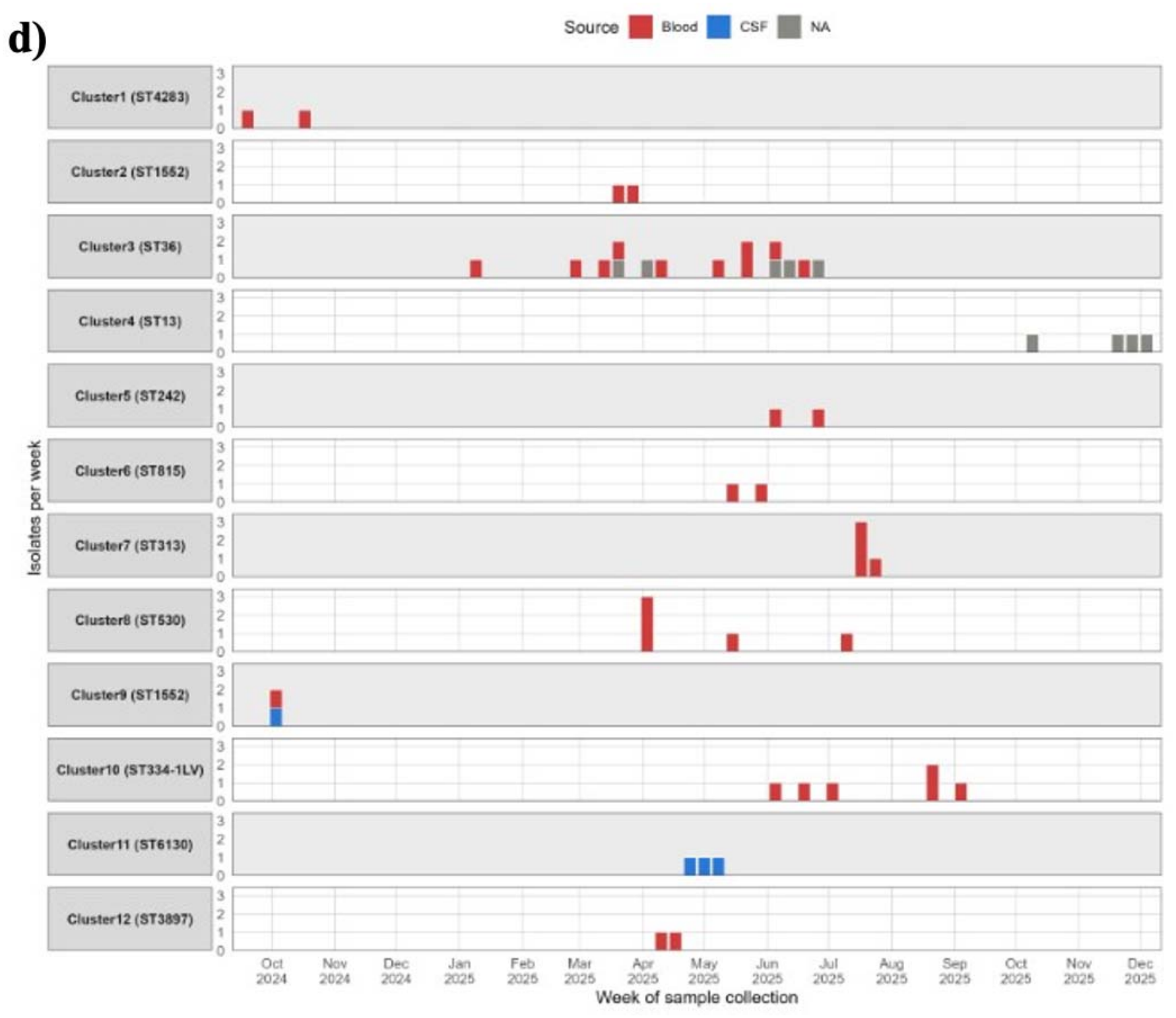
Transmission of neonatal *K. pneumoniae* in Nigeria and Ghana sites. A) Different transmission clusters across STs and time at different sites using a temporal threshold of 8 weeks and a SNP threshold of 15. B) Cluster and transmission proportion within each site. Cluster proportion refers to the number of *Klebsiella* isolates within a cluster divided by the total number of isolates (120). Transmission proportion refers to the number of *Klebsiella* isolates within a cluster subtracted by the index case, all divided by the total number of isolates (120). C) Timeline of clustered isolates stratified by onset of infection. Early-onset sepsis (EOS) is defined as infection occurring ≤ 3 days of life while late-onset sepsis (LOS) is defined as an infection occurring > 3 days of life. D) Timeline of clustered isolates by lineage and specimen source

The 12 transmission clusters ranged from 2–15 isolates (median, 2.5) and showed substantial heterogeneity in duration and genomic diversity (Suppl. Table 6). Within-cluster pairwise distances ranged from 0 SNPs in the ST1552 clusters to 17 SNPs in the ST334-1LV cluster. The ST36 cluster at BUTH was the largest and most sustained, comprising 15 isolates collected over 166 days (9 January–23 June 2025), with 0–16 SNPs (median 4 SNPs). This cluster accounted for 15/17 (88.2%) of the ST36 isolates in the cohort. The ST530 cluster at UPT comprised five isolates over 96 days (13.7 weeks) and showed exceptionally low diversity (mean, 1.2; maximum, 3 SNPs), supporting sustained circulation of a highly conserved clone. In contrast, the ST334-1LV cluster at UITH comprised six isolates over 92 days (13.1 weeks) but showed substantially greater diversity (mean, 13.5; maximum, 17 SNPs), suggesting either longer-standing circulation with greater diversification or repeated introduction of closely related strains. At BUTH, the ST13 cluster comprised four isolates over 58 days (8.3 weeks), indicating a second sustained transmission lineage occurring after what seemed like the resolution of the ST36 cluster. Likewise, multiple clusters were observed at UCTH including ST313, ST6130, ST815 and ST1552, all of which involved ≤ 3 isolates within a 2-week period.

The data suggest less extensive transmission in Ghana. The ST4283 cluster at 37MH comprised two isolates collected 27 days apart with only 1 SNP difference, while the ST1552 cluster at ERH comprised two isolates collected within six days that were genetically identical (0 SNPs). Although these findings provide evidence of recent transmission in both facilities, the small cluster sizes and limited observation window indicate substantially less extensive transmission than the prolonged Nigeria clusters.

Transmission burden varied markedly across the 14 sites. Seven sites (median number of isolates sent = 12) had at least one detected cluster, while MAUTH, NAU, OAUTH, UBTH, HTH, MDS, and SuTH (median number of isolates sent = 4) had no detected transmission clusters. UPT had the highest proportion of isolates belonging to clusters (5/6, 83.3%) and the highest transmission proportion (4/6, 66.7%), entirely attributable to the sustained ST530 lineage. BUTH followed, with 19/24 isolates (79.2%) belonging to clusters and 17/24 (70.8%) classified as transmission-associated, reflecting the concurrent ST36 and ST13 transmission chains. At UITH, 8/14 isolates (57.1%) belonged to clusters and 6/14 (42.9%) were transmission-associated, largely driven by the ST334-1LV and ST242 clusters. UCTH, despite contributing the largest number of isolates (26), had a lower cluster proportion of 42.3% (11/26) and transmission proportion of 26.9% (7/26), with multiple distinct lineages contributing to the detected clusters. UCH and ERH showed comparatively lower burdens, with cluster proportions of 25.0% and 16.7%, respectively, and transmission proportions of 12.5% and 8.3% (Fig 5B).

Stratifying clustered isolates by onset of infection (Fig 5C) showed that early-onset sepsis (EOS) was embedded in nosocomial clusters rather than confined to sporadic cases. Of 49 clustered isolates, 15 (30.6%) were EOS, 27 (55.1%) were late-onset (LOS), and onset was not recorded for seven (14.3%). EOS isolates occurred in eight of 12 clusters, and the ST4283 (37MH) and ST1552 (UCTH) clusters consisted entirely of EOS isolates. The BUTH ST36 cluster showed this most clearly. It contained four EOS isolates, three of which were among its first four isolates (28 February to 21 March 2025). These preceded the expansion of the cluster by LOS cases from April to June, and a further EOS isolate collected on 21 June, two days before the last isolate of the cluster. EOS isolates were also present in the ST334-1LV (2/6), ST313 (1/4), ST815 (1/2) and ST3897 (1/2) clusters. Most clustered isolates were from blood (36/49, 73.5%), while specimen source was not recorded for nine (all four ST13 isolates and five ST36 isolates) (Fig 5D). Four isolates (8.2%) were from CSF, all within two clusters: the ST1552 cluster at UCTH (1/2) and the ST6130 cluster at UCTH, in which all three isolates (3/3) were from CSF. The ST6130 isolates were ESBL-producing (CTX-M-15) *K. quasipneumoniae* collected between 27 April and 7 May 2025.

## Discussion

In this study, we derived a picture of invasive *Klebsiella* from neonates with bloodstream infection at 14 West African facilities. Four findings stand out. First, that very few *Klebsiella* were recovered at those facilities over the study period. An initial study duration of nine months was proposed but was extended when the number of recovered isolates was small. While low blood culture yield in West African settings (Murless-Collins et al., 2023) may account for the low numbers to some degree, this largely reflect limited access to blood culture, a potentially life-saving diagnostic tool for neonates. Stockouts and other challenges that sentinel facilities experienced diminished available blood culture offerings. Secondly, in spite of the small number of isolates received and analyzed for this research, the results show that the population of neonatal *Klebsiella pneumoniae* species complex in these Nigeria and Ghana healthcare facilities is genomically highly diverse, structured into largely sentinel-specific lineages, with limited sequence types (STs) sharing between sites and countries. Thirdly, resistance gene carriage against WHO-recommended empirical regimens for neonatal sepsis is high, with near-universal extended-spectrum beta-lactamase (ESBL) production and frequent aminoglycoside resistance determinants. The most common aminoglycoside resistance gene *aac(6*′*)-Ib-cr* is one that is co-selected by ciprofloxacin, which has been heavily used in West Africa over the last four decades (Deku et al., 2022; Lamikanra et al., 2011) . The most extensively drug-resistant isolates in the cohort carried carbapenemase genes and pan-aminoglycoside resistance mechanisms. Fourth, 40.8% of isolates belonged to putative nosocomial transmission clusters, several of which were sustained over months, pointing to persistent within-facility reservoirs and/or high transmission rates. Together, these findings reinforce recent calls to close infection prevention, diagnostic, surveillance and treatment gaps that continue to drive neonatal sepsis in Africa (Dramowski et al., 2025; Founou et al., 2026).

The predominance of *K. pneumoniae* (85.4%) among *Klebsiella pneumoniae* species complex isolates is consistent with genomic studies of aetiologic agents of neonatal sepsis from low- and middle-income countries (LMICs), including the BARNARDS study(Sands et al., 2021) , and recent Kenyan neonatal unit data (Amulele et al., 2025). The contribution of *K. quasipneumoniae* (10.7%) is notable: this species is indistinguishable from *K. pneumoniae* by conventional and most automated identification methods and is therefore likely under-recognized as a neonatal pathogen in routine practice (Holt et al., 2015; Wyres et al., 2020). The observed ST diversity is comparable to that reported from Malawi (Heinz et al., 2024) and southern Ghana(Lewis et al., 2022) , and exceeds that of typical single-outbreak collections, confirming that neonatal sepsis-associated *Klebsiella pneumoniae* species complex in this region is not driven by one or a few epidemic clones. Nevertheless, nine STs were shared between countries, including the globally disseminated high-risk clones ST15, ST17, ST39, ST45, ST13, ST147 and ST307, which are recognised vehicles of ESBL and carbapenemase genes worldwide (Peirano et al., 2020) . The pronounced site-level dominance of individual lineages, such as ST36 at BUTH, ST334-1LV at UITH, and ST530 at UPT, indicates local amplification within facilities, and shapes the population structure at any given time. Longitudinal data from Malawi demonstrate that dominant *K. pneumoniae* clones are repeatedly replaced over time (Pearse, et al., 2025) , a dynamic that can have direct implications for design and durability of capsule- or O-antigen-based vaccines.

Antimicrobial resistance (AMR) findings have immediate clinical implications. Multidrug resistance was near-universal (91.6%), and ESBL gene carriage (90.8%), driven exclusively by *bla*_CTX-M-15_, mirrors the pan-regional predominance of this enzyme reported across sub-Saharan Africa (Sands et al., 2021; Wen et al., 2021). *Klebsiella* are intrinsically resistant to aminopenicillins. Therefore, the high prevalence of gentamicin-resistance genes (71.7%), confirmed phenotypically (72.9% resistant), undermines the WHO-recommended first-line regimen (ampicillin plus gentamicin), while amikacin, the principal second-line aminoglycoside alternative, is compromised in a smaller but important proportion of isolates (18.6% non-susceptible, despite amikacin-associated resistance determinants in 60.0%, given the discordance (Kakaraskoska Boceska et al., 2024; Thomson et al., 2021). The discrepancy between carriage of amikacin-associated resistance determinants and phenotypic non-susceptibility may partly reflect the predominance of *aac(6*′*)-Ib-cr*. This gene encodes a bifunctional acetyltransferase that modifies aminoglycosides and certain fluoroquinolones, but its activity against amikacin may be insufficient to confer phenotypic resistance at lower expression levels (Dulyayangkul et al., 2024). The undermining of the WHO-recommended first-line regimen is particularly concerning given the high mortality associated with third-generation cephalosporin-resistant Enterobacterales bloodstream infections in African hospitals (Aiken et al., 2023), high third-generation cephalosporin resistance and ESBL gene carriage rates in this study, and the lack of evidence-based, neonate-appropriate alternative regimens (Russell et al., 2023). Most concerning was the detection of 16S rRNA methyltransferases *armA* and *rmtB*, conferring pan-aminoglycoside resistance in seven isolates, all of which co-carried carbapenemase genes (*bla*_NDM-1_, *bla*_NDM-5_ or *bla*_OXA-232_). Five out of these seven were resistant to all antibiotics tested except Tigecycline. One isolate from Ghana was resistant to all antibiotics tested; tigecycline susceptibility was not assessed. These resistance profiles substantially restrict treatment options and may necessitate consideration of reserve agents for which neonatal dosing, safety, availability and efficacy data remain limited (Abrahams et al., 2023). Carbapenemase-producing *Klebsiella pneumoniae* species complex were detected in both countries at comparable proportions (8.7% Nigeria; 7.1% Ghana), with NDM-type enzymes predominating; the dual *bla*_NDM_ plus *bla*_OXA-48-like_ carriage in both Ghana carbapenemase producers echoes earlier reports of OXA-181-producing *K. pneumoniae* in a Ghana neonatal unit (Labi et al., 2020) . These observations are consistent with the documented global rise of carbapenem-resistant *K*. *pneumoniae* in neonates and underscore the urgency of updating empirical treatment algorithms (Sisay et al., 2024). This in turn is made difficult by the narrow repertoire of broad-spectrum antimicrobials that are safe and available in LMICs to use in neonates (Adeoye et al., 2025).

Taken together, the phenotypic and genomic data indicate that neither the first-line nor the cephalosporin-based second-line WHO regimen would reliably be active against most neonatal *Klebsiella* bloodstream isolates in these hospitals. These findings support reviewing empirical guidance using local, lineage-aware susceptibility data rather than regional averages, prioritising access to blood culture and rapid AST, and pairing phenotypic AST with genomic surveillance at sentinel sites so that high-risk gene and lineage combinations are detected before the remaining options are lost.

In contrast to the extensive resistance burden, classical hypervirulence determinants were absent. No isolate carried aerobactin, salmochelin, colibactin or *rmp*ADC loci, with yersiniabactin loci (41.7%) being the only detected siderophore gene, confirming that neonatal *Klebsiella* infections are caused by classical, multidrug-resistant lineages rather than convergent hypervirulent clones.

High plasmid replicon multiplicity was strongly associated with multidrug resistance, and several replicon–resistance associations survived multiple-testing correction, notably IncR, Col440I and IncFIB(Mar) with gentamicin resistance, and IncX3 with carbapenemase production. IncX3 plasmids are well-characterised vehicles of *bla*_NDM_ dissemination (Ariyoshi et al., 2022), and their enrichment among carbapenemase producers here suggests plasmid-mediated spread of carbapenem resistance across genetically unrelated lineages, a mechanism that can accelerate dissemination beyond clonal expansion alone.

The transmission analysis adds to growing evidence that a substantial proportion of neonatal sepsis *Klebsiella* is healthcare-associated. Our cluster proportion (40.8%) is lower than the >50% pooled estimate from a recent 13-country analysis but is similar to a Western Africa data obtained from one and two sites from Ghana and Nigeria respectively (Odih et al., 2026) .

However, it was conducted in a context of lower access to blood culture. The succession of an ST36 cluster by an ST13 cluster at BUTH mirrors the sequential, polyclonal outbreaks described in a West African neonatal unit (Okomo et al., 2020), suggesting that suppression of one lineage without addressing underlying environmental and infection prevention and control (IPC) deficits simply permits its replacement by another. Encouragingly, bundled IPC interventions have demonstrably reduced neonatal bloodstream infections and *Klebsiella* transmission in comparable settings(Dramowski et al., 2022; Fitzgerald et al., 2022; Mwananyanda et al., 2019; Phillips et al., 2025).

The presence of EOS isolates within genomically linked, time-bounded clusters is notable, because EOS is conventionally attributed to vertical or peripartum acquisition and LOS to postnatal hospital exposure. Our data suggest that facility-level transmission also reaches neonates at or shortly after birth. Several non-exclusive routes could explain this. These include maternal acquisition of a hospital-adapted clone during antenatal or intrapartum contact with the facility, contamination of labour-ward or early postnatal equipment and surfaces, and ward acquisition within the first days of life, which is classed as EOS by timing but is hospital-acquired in mechanism. A genomic study of isolates recovered from a Zambian neonatal unit similarly found clusters with onset within two days of admission alongside clusters with delayed onset, which the authors interpreted as different contamination sources (Phillips et al., 2026). A Malawian study found that ESBL *K. pneumoniae* was transmitted via maternal hands, cots and ward surfaces (Pearse, Lester, et al., 2025), which implicates the mother and the immediate postnatal environment in the chain. The ST36 cluster at BUTH fits a model in which the clone entered through the delivery and early postnatal interface, was amplified among neonates already on the unit, and continued to seed new EOS cases late in the cluster. The two ST4283 isolates at 37MH, both EOS, one SNP apart and 27 days apart, likewise point to a persistent local source over a month. Without maternal or environmental samples, we cannot establish the direction of transmission, but infection prevention and control efforts focused solely on the neonatal unit may miss this interface. The ST6130 cluster was the only lineage in which every clustered isolate came from CSF, indicating a small outbreak of ESBL-producing *K. quasipneumoniae* meningitis at UCTH, two of whose three cases were EOS. *K. pneumoniae* is among the leading causes of culture-confirmed neonatal bacterial meningitis in resource-limited settings, with high rates of multidrug resistance (Biset et al., 2021).

New interventions are needed to augment IPC in preventing neonatal infection and modelling suggests substantial health and economic benefits of vaccination in LMICs (Impalli et al., 2026; Kumar et al., 2023). Options for maternal vaccination against *K. pneumoniae* are in development, with some early clinical data now available (Alaimo et al., 2026). However, the high ST and antigenic diversity we observed, alongside evidence of temporal clonal replacement, means that multivalent formulations will need to be benchmarked against contemporaneous, regionally representative genomic data. This in turn will require surveillance to inform vaccine content and strategy (Dangor et al., 2024; Iwu-Jaja et al., 2026; Stanton et al., 2026; Wantuch et al., 2025). Embedding genomic surveillance within national AMR action plans and regional surveillance networks, as advocated for genomics-informed public health systems generally, would enable earlier outbreak detection, more rational empiric therapy and better-defined vaccine target coverage(Gardy & Loman, 2018; Tornimbene et al., 2022).

The low number of isolates studied is a limitation and, as earlier discussed, a reflection of limited access to blood culture. Eight intended sites dropped out of the study due to logistical and resource challenges. Those that participated did not send in isolates for periods in which consumables, particularly blood culture bottles were unavailable and other roadblocks prevented sample processing (companion paper, David et al). Ultimately, sampling was uneven across the 14 sentinels, with several sites contributing less than five isolates. Hence, site- and country-level diversity estimates are descriptive and sensitive to sampling intensity. Furthermore, clusters were inferred using heuristic SNP and temporal thresholds which may be imperfect in partially sampled outbreaks and may not transfer uniformly across lineages with differing evolutionary rates.

## Conclusion

Neonatal bloodstream infection-associated *Klebsiella pneumoniae* species complex in Ghana and Nigeria is characterised by high genomic diversity, predominantly local hospital lineages, and circulation of globally important high-risk clones. AMR is extensive, with near-universal ESBL-associated resistance and substantial aminoglycoside resistance. The co-occurrence of carbapenemase and pan-aminoglycoside resistance in some isolates severely limits therapeutic options. Importantly, >40% of isolates belonged to putative nosocomial transmission clusters, including prolonged clusters consistent with persistent hospital reservoirs. Strengthened infection prevention and control, environmental surveillance, and routine genomic surveillance are therefore urgently needed. These genomic data also provide an important regional baseline for reviewing empirical treatment strategies and guiding the development and evaluation of maternal *Klebsiella* vaccines.

## Acknowledgements

We gratefully acknowledge clinical and diagnostic laboratory staff at the Department of Pharmaceutical Microbiology and Biotechnology, Faculty of Pharmaceutical sciences, University of Ibadan, Ibadan, Nigeria; University of Ilorin Teaching Hospital, Ilorin, Kwara State, Nigeria; and Babcock University Teaching Hospital, Ilishan-Remo, Ogun State, Nigeria, who initially accepted to contribute to this study. The authors would like to appreciate El-Shama Q. A. Nwoko, Mariam A. Odebode, Bolatito I. Elegbede, Oluwole Pamilerin, Temitope Omotoye, Emeka Victor, Omowumi Y. Osetoba, Adeola Ibirogba, Adewumi Aderinto, Gabriel Akpede, Oluwadamilola A. Sadare and Joel A. Oke for logistical, laboratory and technical assistance. We thank Erkison E. Odih, Hajo Grundmann, Sonia Sia and El-Shama Q. A. Nwoko for helpful discussions.

## References

Abrahams, I., Dramowski, A., Moloto, K., Lloyd, L., Whitelaw, A., & Bekker, A. (2023). Colistin use in a carbapenem-resistant Enterobacterales outbreak at a South African neonatal unit. Southern African Journal of Infectious Diseases, 38(1). 10.4102/SAJID.V38I1.487

Adeoye, M. O., Agboeze, T. C., Adegoke, J. A., & Okeke, I. N. (2025). Beyond high cost: Pharmaceutic low-resource setting barriers to antibacterial access. PLOS Global Public Health, 5(3), e0004280. 10.1371/JOURNAL.PGPH.0004280

Aiken, A. M., Rehman, A. M., de Kraker, M. E. A., Madrid, L., Kebede, M., Labi, A. K., Obeng-Nkrumah, N., Nyamwaya, B., Kagucia, E., Cocker, D., Kawaza, K., Lester, R., Iregbu, K. C., Medugu, N., Nwajiobi-Princewill, P. I., Dramowski, A., Sonda, T., Hemed, A., Fwoloshi, S., … Nakazwe, R. (2023). Mortality associated with third-generation cephalosporin resistance in Enterobacterales bloodstream infections at eight sub-Saharan African hospitals (MBIRA): a prospective cohort study. The Lancet Infectious Diseases, 23(11), 1280–1290. 10.1016/S1473-3099(23)00233-5

Alaimo, C., Karaky, N., Lawrence, R., Bownes, E., Haffner, S., Kowarik, M., Goldblatt, D., & Martin, P. (2026). Safety and Immunogenicity of a Klebsiella pneumoniae Tetravalent Bioconjugate Vaccine (Kleb4V) Administered to Healthy Adults: A First-in-Human Phase I/II Randomized and Controlled Study. The Journal of Infectious Diseases, 233(2), e342–e351. 10.1093/INFDIS/JIAF600

Amulele, A. V., Orindi, B., Ndumba, M., Tigoi, C., Omuoyo, D., Kahindi, E., Gumbi, W., Ndwiga, L., Timbwa, M., Manyasi, C., Kombo, A., Obiero, C., Webster, H., Stoesser, N., Scott, J. A. G., & Berkley, J. A. (2025). Genomic epidemiology of Klebsiella pneumoniae neonatal and infant sepsis in Kenyan hospitals. medRxiv, 2025.10.30.25339129. 10.1101/2025.10.30.25339129

Ariyoshi, T., Aoki, K., Kubota, H., Sadamasu, K., Ishii, Y., & Tateda, K. (2022). Molecular Characterization of blaNDM-Carrying IncX3 Plasmids: blaNDM-16b Likely Emerged from a Mutation of blaNDM-5 on IncX3 Plasmid. Microbiology Spectrum, 10(4), e01449–22. 10.1128/SPECTRUM.01449-22

Biset, S., Benti, A., Molla, L., Yimer, S., Cherkos, T., Eyayu, Y., Ebabu, A., Kasew, D., & Ambachew, A. (2021). Etiology of Neonatal Bacterial Meningitis and Their Antibiotic Susceptibility Pattern at the University of Gondar Comprehensive Specialized Hospital, Ethiopia: A Seven-Year Retrospective Study. Infection and Drug Resistance, 14, 1703–1711. 10.2147/IDR.S307156

Boceska, B. K., Vilken, T., Xavier, B. B., Lammens, C., Ellis, S., O’Brien, S., Costa, R. M. A. da, Cook, A., Russell, N., Bielicki, J., Berezin, E. N., Roilides, E., Luca, M. De, Romani, L., Ballot, D., Dramowski, A., Wadula, J., Lochindarat, S., Boonkasidecha, S., … Goossens, H. (2023). Identification of potential novel combination antibiotic regimens based on drug-susceptibility and genetic diversity of Gram-negative bacteria causing neonatal sepsis in low-and middle-income countries. medRxiv, *17*, 2023.10.20.23296805. 10.1101/2023.10.20.23296805

Carattoli, A., Zankari, E., Garciá-Fernández, A., Larsen, M. V., Lund, O., Villa, L., Aarestrup, F. M., & Hasman, H. (2014). In silico detection and typing of plasmids using PlasmidFinder and plasmid multilocus sequence typing. Antimicrobial Agents and Chemotherapy, 58(7), 3895– 3903. 10.1128/AAC.02412-14

Carlos, C. C., Masim, M. A. L., Lagrada, M. L., Gayeta, J. M., Macaranas, P. K. V., Sia, S. B., Facun, M. A. M., Palarca, J. F. C., Olorosa, A. M., Cueno, G. A. C., Abrudan, M., Abudahab, K., Argimón, S., Kekre, M., Underwood, A., Stelling, J., Aanensen, D. M., Harste, H., Muddyman, D., … Vegvari, C. (2021). Genome Sequencing Identifies Previously Unrecognized Klebsiella pneumoniae Outbreaks in Neonatal Intensive Care Units in the Philippines. Clinical Infectious Diseases: An Official Publication of the Infectious Diseases Society of America, 73(Suppl 4), S316. 10.1093/CID/CIAB776

Croucher, N. J., Page, A. J., Connor, T. R., Delaney, A. J., Keane, J. A., Bentley, S. D., Parkhill, J., & Harris, S. R. (2015). Rapid phylogenetic analysis of large samples of recombinant bacterial whole genome sequences using Gubbins. Nucleic Acids Research, 43(3), e15–e15. 10.1093/NAR/GKU1196

Dangor, Z., Benson, N., Berkley, J. A., Bielicki, J., Bijsma, M. W., Broad, J., Buurman, E. T., Cross, A., Duffy, E. M., Holt, K. E., Iroh Tam, P. Y., Jit, M., Karampatsas, K., Katwere, M., Kwatra, G., Laxminarayan, R., Le Doare, K., Mboizi, R., Micoli, F., … Madhi, S. A. (2024). Vaccine value profile for Klebsiella pneumoniae. Vaccine, 42(19), S125–S141. 10.1016/J.VACCINE.2024.02.072

Deku, J. G., Duedu, K. O., Ativi, E., Kpene, G. E., & Feglo, P. K. (2022). Burden of Fluoroquinolone Resistance in Clinical Isolates of Escherichia coli at the Ho Teaching Hospital, Ghana. Ethiopian Journal of Health Sciences, 32(1), 93. 10.4314/EJHS.V32I1.11

Dramowski, A., Aucamp, M., Beales, E., Bekker, A., Cotton, M. F., Fitzgerald, F. C., Labi, A. K., Russell, N., Strysko, J., Whitelaw, A., & Coffin, S. (2022). Healthcare-Associated Infection Prevention Interventions for Neonates in Resource-Limited Settings. Frontiers in Pediatrics, 10, 919403. 10.3389/FPED.2022.919403/FULL

Dramowski, A., Bolton, L., Fitzgerald, F., & Bekker, A. (2025). Neonatal Sepsis in Low- and Middle-income Countries: Where Are We Now? Pediatric Infectious Disease Journal, 44(6), e207–e210. 10.1097/INF.0000000000004815

Fitzgerald, F. C., Zingg, W., Chimhini, G., Chimhuya, S., Wittmann, S., Brotherton, H., Olaru, I. D., Neal, S. R., Russell, N., Da Silva, A. R. A., Sharland, M., Seale, A. C., Cotton, M. F., Coffin, S., & Dramowski, A. (2022). The Impact of Interventions to Prevent Neonatal Healthcare-associated Infections in Low-and Middle-income Countries: A Systematic Review. The Pediatric Infectious Disease Journal, 41(3S), S26–S35. 10.1097/INF.0000000000003320

Founou, L. L., Founou, R. C., Charani, E., Gwanyama, N., Dramowski, A., & Feasey, N. (2026). Neonatal sepsis in Africa: what are we missing? The Lancet Microbe, 101374. 10.1016/J.LANMIC.2026.101374

Gardy, J. L., & Loman, N. J. (2018). Towards a genomics-informed, real-time, global pathogen surveillance system. Nature Reviews. Genetics, 19(1), 9–20. 10.1038/NRG.2017.88

Heinz, E., Pearse, O., Zuza, A., Bilima, S., Msefula, C., Musicha, P., Siyabu, P., Tewesa, E., Graf, F. E., Lester, R., Lissauer, S., Cornick, J., Lewis, J. M., Kawaza, K., Thomson, N. R., & Feasey, N. A. (2024). Longitudinal analysis within one hospital in sub-Saharan Africa over 20 years reveals repeated replacements of dominant clones of Klebsiella pneumoniae and stresses the importance to include temporal patterns for vaccine design considerations. Genome Medicine, 16(1), 67. 10.1186/S13073-024-01342-3

Holt, K. E., Wertheim, H., Zadoks, R. N., Baker, S., Whitehouse, C. A., Dance, D., Jenney, A., Connor, T. R., Hsu, L. Y., Severin, J., Brisse, S., Cao, H., Wilksch, J., Gorrie, C., Schultz, M. B., Edwards, D. J., Van Nguyen, K., Nguyen, T. V., Dao, T. T., … Thomson, N. R. (2015). Genomic analysis of diversity, population structure, virulence, and antimicrobial resistance in Klebsiella pneumoniae, an urgent threat to public health. Proceedings of the National Academy of Sciences of the United States of America, 112(27), E3574–E3581. 10.1073/PNAS.1501049112;WGROUP:STRING:PUBLICATION

Impalli, I., Kalanxhi, E., Street, H. R., Kumar, C. K., & Laxminarayan, R. (2026). Economic impact of a maternal Klebsiella pneumoniae vaccine: estimates for 107 low-and middle-income countries. Philosophical Transactions of the Royal Society of London. Series B, Biological Sciences, 381(1944). 10.1098/RSTB.2025.0002/480392

Iwu-Jaja, C., Mazingisa, A. V., Jaca, A., Iwu, C. D., & Wiysonge, C. S. (2026). Klebsiella vaccine research and development in Africa: a rapid scoping review of current evidence and future priorities. BMJ Public Health, 4(Suppl 1), e004451. 10.1136/BMJPH-2025-004451

Kakaraskoska Boceska, B., Vilken, T., Xavier, B. B., Kostyanev, T., Lin, Q., Lammens, C., Ellis, S., O’Brien, S., da Costa, R. M. A., Cook, A., Russell, N., Bielicki, J., Riddell, A., Stohr, W., Walker, A. S., Berezin, E. N., Roilides, E., De Luca, M., Romani, L., … Goossens, H. (2024). Assessment of three antibiotic combination regimens against Gram-negative bacteria causing neonatal sepsis in low-and middle-income countries. Nature Communications 2024 15:1*, 15(1), 3947*-. 10.1038/s41467-024-48296-z

Kumar, C. K., Sands, K., Walsh, T. R., OBrien, S., Sharland, M., Lewnard, J. A., Hu, H., Srikantiah, P., & Laxminarayan, R. (2023). Global, regional, and national estimates of the impact of a maternal Klebsiella pneumoniae vaccine: A Bayesian modeling analysis. PLoS Medicine, 20(5). 10.1371/JOURNAL.PMED.1004239

Labi, A. K., Nielsen, K. L., Marvig, R. L., Bjerrum, S., Enweronu-Laryea, C., Bennedb k, M., Newman, M. J., Ayibor, P. K., Andersen, L. P., & Kurtzhals, J. rgen A. L. (2020). Oxacillinase-181 Carbapenemase-Producing Klebsiella pneumoniae in Neonatal Intensive Care Unit, Ghana, 2017–2019 -Volume 26, Number 9—September 2020 - Emerging Infectious Diseases journal - CDC. Emerging Infectious Diseases, *26*(9), 2235–2238. 10.3201/EID2609.200562

Lam, M. M. C., Wick, R. R., Judd, L. M., Holt, K. E., & Wyres, K. L. (2022). Kaptive 2.0: updated capsule and lipopolysaccharide locus typing for the Klebsiella pneumoniae species complex. Microbial Genomics, 8(3), 000800. 10.1099/MGEN.0.000800/CITE/REFWORKS

Lam, M. M. C., Wick, R. R., Watts, S. C., Cerdeira, L. T., Wyres, K. L., & Holt, K. E. (2021). A genomic surveillance framework and genotyping tool for Klebsiella pneumoniae and its related species complex. Nature Communications 2021 12:1, *12*(1), 4188-. 10.1038/s41467-021-24448-3

Lamikanra, A., Crowe, J. L., Lijek, R. S., Odetoyin, B. W., Wain, J., Aboderin, A. O., & Okeke, I. N. (2011). Rapid evolution of fluoroquinolone-resistant Escherichia coli in Nigeria is temporally associated with fluoroquinolone use. BMC Infectious Diseases, 11. 10.1186/1471-2334-11-312

Lewis, J. M., Mphasa, M., Banda, R., Beale, M. A., Mallewa, J., Heinz, E., Thomson, N. R., & Feasey, N. A. (2022). Genomic and antigenic diversity of colonizing Klebsiella pneumoniae isolates mirrors that of invasive isolates in Blantyre, Malawi. Microbial Genomics, 8(3), 000778. 10.1099/MGEN.0.000778/CITE/REFWORKS

Mashau, R. C., Meiring, S. T., Dramowski, A., Magobo, R. E., Quan, V. C., Perovic, O., von Gottberg, A., Cohen, C., Velaphi, S., van Schalkwyk, E., & Govender, N. P. (2022). Culture-confirmed neonatal bloodstream infections and meningitis in South Africa, 2014-19: a cross-sectional study. The Lancet. Global Health, *10*(8), e1170–e1178. 10.1016/S2214-109X(22)00246-7

Medugu, N., Iregbu, K., Tam, P. Y. I., & Obaro, S. (2018). Aetiology of neonatal sepsis in Nigeria, and relevance of Group b streptococcus: A systematic review. PLoS ONE, 13(7), e0200350. 10.1371/JOURNAL.PONE.0200350

Mills, R. O., Dadzie, I., Le-Viet, T., Baker, D. J., Addy, H. P. K., Akwetey, S. A., Donkoh, I. E., Quansah, E., Semanshia, P. S., Morgan, J., Mensah, A., Adade, N. E., Ampah, E. O., Owusu, E., Mwintige, P., Amoako, E. O., Spadar, A., Holt, K. E., & Foster-Nyarko, E. (2024). Genomic diversity and antimicrobial resistance in clinical Klebsiella pneumoniae isolates from tertiary hospitals in Southern Ghana. The Journal of Antimicrobial Chemotherapy, 79(7), 1529–1539. 10.1093/JAC/DKAE123

Minh, B. Q., Schmidt, H. A., Chernomor, O., Schrempf, D., Woodhams, M. D., Von Haeseler, A., & Lanfear, R. (2020). IQ-TREE 2: New Models and Efficient Methods for Phylogenetic Inference in the Genomic Era. Molecular Biology and Evolution, 37(5), 1530–1534. 10.1093/MOLBEV/MSAA015

Murless-Collins, S., Kawaza, K., Salim, N., Molyneux, E. M., Chiume, M., Aluvaala, J., Macharia, W. M., Ezeaka, V. C., Odedere, O., Shamba, D., Tillya, R., Penzias, R. E., Ezenwa, B. N., Ohuma, E. O., Cross, J. H., & Lawn, J. E. (2023). Blood culture versus antibiotic use for neonatal inpatients in 61 hospitals implementing with the NEST360 Alliance in Kenya, Malawi, Nigeria, and Tanzania: a cross-sectional study. BMC Pediatrics 2023 23:2, 23(2), 568-. 10.1186/S12887-023-04343-0

Mwananyanda, L., Pierre, C., Mwansa, J., Cowden, C., Localio, A. R., Kapasa, M. L., MacHona, S., Musyani, C. L., Chilufya, M. M., Munanjala, G., Lyondo, A., Bates, M. A., Coffin, S. E., & Hamer, D. H. (2019). Preventing Bloodstream Infections and Death in Zambian Neonates: Impact of a Low-cost Infection Control Bundle. Clinical Infectious Diseases, 69(8), 1360–1367. 10.1093/CID/CIY1114

Odih, E. E., Abdulahi, J. A., Amulele, A. V., Bates, M., Heinz, E., Hu, W., Jain, K., Magobo, R., Olwagen, C. P., Tembo, J. M., Sonda, T., Strysko, J., Tigoi, C. C., Bittinger, K., Cornick, J., Foster-Nyarko, E., Gumbi, W., Jones, S. M., Musyani, C. L., … Holt, K. E. (2026). Contribution of nosocomial transmission to Klebsiella pneumoniae neonatal sepsis in Africa and South Asia: An observational study of infection clusters inferred from pathogen genomics and temporal data. PLOS Medicine, 23(5), e1005077. 10.1371/JOURNAL.PMED.1005077

Okomo, U., Senghore, M., Darboe, S., Bojang, E., Zaman, S. M. A., Hossain, M. J., Nwakanma, D., Le Doare, K., Holt, K. E., Hos, N. J., Lawn, J. E., Bentley, S. D., & Kampmann, B. (2020). Investigation of sequential outbreaks of Burkholderia cepacia and multidrug-resistant extended spectrum β-lactamase producing Klebsiella species in a West African tertiary hospital neonatal unit: a retrospective genomic analysis. The Lancet Microbe, 1(3), e119–e129. 10.1016/S2666-5247(20)30061-6

Pearse, O., Lester, R., Zuza, A., Mangochi, H., Siyabu, P., Tewesa, E., Edwards, T., Thomson, N. R., Kawaza, K., Musicha, P., Cornick, J., Heinz, E., Feasey, N., & Jewell, C. (2025). Extended-Spectrum Beta-Lactamase Klebsiella pneumoniae on a Malawian neonatal unit is amplified by neonates and transmitted by maternal hands, cots and ward surfaces. medRxiv, 2025.08.13.25333346. 10.1101/2025.08.13.25333346

Pearse, O., Zuza, A., Tewesa, E., Siyabu, P., Fraser, A. J., Cornick, J., Kawaza, K., Musicha, P., Thomson, N. R., Feasey, N. A., & Heinz, E. (2025). High diversity of Escherichia coli causing invasive disease in neonates in Malawi poses challenges for O-antigen based vaccine approach. Communications Medicine 2025 5:1, 5(1), 298-. 10.1038/s43856-025-01007-1

Peirano, G., Chen, L., Kreiswirth, B. N., & Pitouta, J. D. D. (2020). Emerging antimicrobial-resistant high-risk klebsiella pneumoniae clones ST307 and ST147. Antimicrobial Agents and Chemotherapy, 64(10). 10.1128/AAC.01148-20;REQUESTEDJOURNAL:JOURNAL:AAC;JOURNAL:JOURNAL:AAC;WGROUP:STRIN G:PUBLICATION

Phillips, L. T., Bates, M., Coffin, S. E., Foster-Nyarko, E., Kapasa, M., Machona, S., Mwananyanda, L., Mwansa, J. C. L., Musyani, C. L., Tembo, J. M., Egbe, F. N., Holt, K. E., & Hamer, D. H. (2026). Transmission dynamics of Klebsiella pneumoniae in a neonatal intensive care unit in Zambia before and after an infection control bundle. PLOS Global Public Health, 6(2), e0005965. 10.1371/JOURNAL.PGPH.0005965

Phillips, L. T., Bates, M., Coffin, S. E., Foster-Nyarko, E., Kapasa, M., Machona, S., Mwananyanda, L., Mwansa, J. C., Musyani, C. L., Tembo, J. M., Egbe, F. N., Holt, K. E., & Hamer, D. H. (2025). Transmission dynamics of Klebsiella pneumoniae in a neonatal intensive care unit in Zambia before and after an infection control bundle. medRxiv, 2025.11.12.25340082. 10.1101/2025.11.12.25340082

Recommended antibiotics for neonatal sepsis largely ineffective in low-resource nations, study finds | CIDRAP. (n.d.). Retrieved November 14, 2026, from https://www.cidrap.umn.edu/antimicrobial-stewardship/recommended-antibiotics-neonatal-sepsis-largely-ineffective-low-resource

Russell, N. J., Stohr, W., Plakka, N., Cook, A., Berkley, J. A., Adhisivam, B., Agarwal, R., Ahmed, N. U., Balasegaram, M., Ballot, D., Bekker, A., Berezin, E. N., Bilardi, D., Boonkasecha, S., Carvalheiro, C. G., Chami, N., Chaurasia, S., Chiurchiu, S., Colas, V. R. F., … Sharland, M. (2023). Patterns of antibiotic use, pathogens, and prediction of mortality in hospitalized neonates and young infants with sepsis: A global neonatal sepsis observational cohort study (NeoOBS). PLoS Medicine, 20(6). 10.1371/JOURNAL.PMED.1004179

Sands, K., Carvalho, M. J., Portal, E., Thomson, K., Dyer, C., Akpulu, C., Andrews, R., Ferreira, A., Gillespie, D., Hender, T., Hood, K., Mathias, J., Milton, R., Nieto, M., Taiyari, K., Chan, G. J., Bekele, D., Solomon, S., Basu, S., … Walsh, T. R. (2021). Characterization of antimicrobial-resistant Gram-negative bacteria that cause neonatal sepsis in seven low-and middle-income countries. Nature Microbiology, 6(4), 512–523. 10.1038/S41564-021-00870-7

Sisay, A., Asmare, Z., Kumie, G., Gashaw, Y., Getachew, E., Ashagre, A., Nigatie, M., Ayana, S., Misganaw, T., Dejazmach, Z., Abebe, W., Gedfie, S., Tadesse, S., Gashaw, M., Jemal, A., Kassahun, W., Kidie, A. A., Abate, B. B., Mulugeta, C., … Reta, M. A. (2024). Prevalence of carbapenem-resistant gram-negative bacteria among neonates suspected for sepsis in Africa: a systematic review and meta-analysis. BMC Infectious Diseases, 24(1), 838. 10.1186/S12879-024-09747-6

Stanton, T. D., Hetland, M. A. K., Löhr, I. H., Holt, K. E., & Wyres, K. L. (2025). Fast and accurate in silico antigen typing with Kaptive 3. Microbial Genomics, 11(6), 001428. 10.1099/MGEN.0.001428/CITE/REFWORKS

Stanton, T. D., Keegan, S. P., Abdulahi, J. A., Amulele, A. V., Bates, M., Heinz, E., Hooda, Y., Hu, W., Jain, K., Kanwar, S., Magobo, R., Olwagen, C. P., Tembo, J. M., Sonda, T., Strysko, J., Tigoi, C. C., Amin, S. A., Bittinger, K., Cornick, J., … Holt, K. E. (2026). Distribution of capsule and O types in Klebsiella pneumoniae causing neonatal sepsis in Africa and South Asia: A meta-analysis of genome-predicted serotype prevalence to inform potential vaccine coverage. PLoS Medicine, 23(1). 10.1371/JOURNAL.PMED.1004879

Thomson, K. M., Dyer, C., Liu, F., Sands, K., Portal, E., Carvalho, M. J., Barrell, M., Boostrom, I., Dunachie, S., Farzana, R., Ferreira, A., Frayne, F., Hassan, B., Jones, E., Jones, L., Mathias, J., Milton, R., Rees, J., Chan, G. J., … Parkhill, J. (2021). Effects of antibiotic resistance, drug target attainment, bacterial pathogenicity and virulence, and antibiotic access and affordability on outcomes in neonatal sepsis: an international microbiology and drug evaluation prospective substudy (BARNARDS). The Lancet Infectious Diseases, 21(12), 1677–1688. 10.1016/S1473-3099(21)00050-5

Tornimbene, B., Eremin, S., Abednego, R., Abualas, E. O., Boutiba, I., Egwuenu, A., Fuller, W., Gahimbare, L., Githii, S., Kasambara, W., Lukwesa-Musyani, C., Miamina, F. A., Mtapuri-Zinyowera, S., Najjuka, G., Perovic, O., Zayed, B., Ahmed, Y. A., Ismail, M. T., & Pessoa da Silva, C. L. (2022). Global Antimicrobial Resistance and Use Surveillance System on the African continent: Early implementation 2017-2019. African Journal of Laboratory Medicine, 11(1). 10.4102/AJLM.V11I1.1594

Wantuch, P. L., Robinson, L. S., Knoot, C. J., Darwech, I., Matsuguma, A. M., Vinogradov, E., Scott, N. E., Harding, C. M., & Rosen, D. A. (2025). A multivalent capsule vaccine protects against Klebsiella pneumoniae bloodstream infections in healthy and immunocompromised mice. Npj Vaccines 2025 10:1, 10(1), 270-. 10.1038/s41541-025-01314-7

Wen, S. C. H., Ezure, Y., Rolley, L., Spurling, G., Lau, C. L., Riaz, S., Paterson, D. L., & Irwin, A. D. (2021). Gram-negative neonatal sepsis in low-and lower-middle-income countries and WHO empirical antibiotic recommendations: A systematic review and meta-analysis. PLoS Medicine, 18(9), e1003787. 10.1371/JOURNAL.PMED.1003787

Wyres, K. L., Lam, M. M. C., & Holt, K. E. (2020). Population genomics of Klebsiella pneumoniae. Nature Reviews Microbiology 2020 18:6, 18(6), 344–359. 10.1038/s41579-019-0315-1

Wyres, K. L., Wick, R. R., Gorrie, C., Jenney, A., Follador, R., Thomson, N. R., & Holt, K. E. (2016). Identification of Klebsiella capsule synthesis loci from whole genome data. Microbial Genomics, 2(12), e000102. 10.1099/MGEN.0.000102/CITE/REFWORKS

